# MolLift: Target-State 3D Conformer Generation under Partial 2D Projection Constraints

**DOI:** 10.64898/2026.12.29.777243

**Authors:** Yu Wang, Wenhao Ji, Qianyi Fu, Xiangrui Li, Fuming Zeng, Weihuan Zeng, Xin Gao, Shiwei Sun

**Affiliations:** State Key Laboratory of Processors, Institute of Computing Technology, Chinese Academy of Sciences, Beijing 100190, China; Syneron Bio Beijing Co., Ltd., Beijing 100176, China; University of Chinese Academy of Sciences, Beijing 100049, China; Xiamen University, Xiamen, Fujian 361005, China; Computer Science Program, Computer, Electrical and Mathematical Sciences and Engineering Division, King Abdullah University of Science and Technology (KAUST), Thuwal 23955-6900, Kingdom of Saudi Arabia; Center of Excellence for Smart Health (KCSH), King Abdullah University of Science and Technology (KAUST), Thuwal 23955-6900, Kingdom of Saudi Arabia; Center of Excellence on Generative AI, King Abdullah University of Science and Technology (KAUST), Thuwal 23955-6900, Kingdom of Saudi Arabia

## Abstract

Molecular function frequently depends on specific three-dimensional conformational states, yet isolating a state of interest within ensembles generated solely from molecular connectivity remains challenging. Here, we introduce MolLift, a projection-conditioned generative framework that couples molecular connectivity with complete or partial atom-aligned two-dimensional observations via a conditional flow model to recover target-state conformations. Under complete projections, MolLift achieves mean oracle best-of-10 root-mean-square deviations (RMSDs) below 0.1 Å on both GEOM-QM9 and GEOM-Drugs, while retaining target-state recovery from partial observations and extending to larger, more flexible peptides upon fine-tuning. Evaluated on manually annotated projections from a retrospective case series of 19 published peptide illustrations, the peptide-adapted workflow attains a mean selected-output RMSD of approximately 2.5 Å. Together, these results demonstrate the potential of leveraging incomplete spatial information from the chemical literature to construct actionable three-dimensional molecular models.

**For Table of Contents Only:** 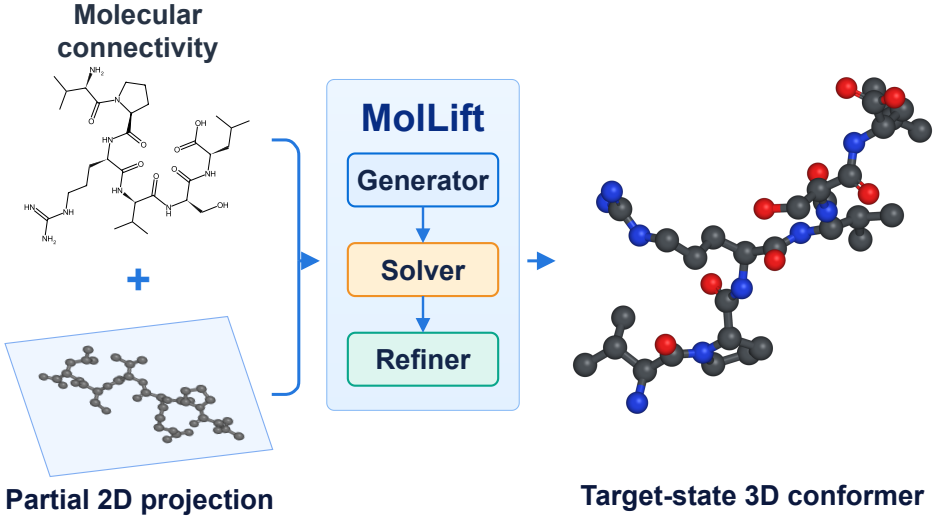

## Introduction

Molecular behavior depends not only on chemical connectivity but also on the three-dimensional conformational state adopted by a molecule. A single molecular graph can correspond to many geometrically and energetically accessible conformers, whereas a particular analysis often concerns one specific state, such as a bound or otherwise functionally relevant conformation.^1^ Importantly, the conformation adopted in a molecular complex need not correspond to the lowest-energy state of the isolated molecule, and substantial conformational reorganization can accompany binding.^2^ Previous efforts to bias conformational ensembles toward bioactive-like structures further illustrate the distinction between sampling conformers and recovering a particular state of interest.^3^ Thus, when information about a target state is available, the relevant problem is not only how to generate chemically reasonable three-dimensional coordinates, but how to direct conformational generation toward that specific state.

Conformer-generation methods have made substantial progress in exploring the structural space compatible with molecular connectivity.^4,5^ Classical approaches combine systematic or knowledge-based torsional sampling, distance geometry, and energy-based filtering or optimization, as exemplified by OMEGA, ConfGen, ETKDG, and CREST.^6–9^ More recently, learned generative models have introduced distance-based probabilistic generation, gradient-field modeling, geometric and torsional diffusion, equivariant flow matching, conformer-field representations, and diffusion-transformer architectures for sampling molecular conformations from molecular graphs.^10–17^ These approaches address, in different ways, the general task of modeling conformational distributions conditioned primarily on molecular identity and connectivity. When the objective is instead to recover a specified structural state for which additional spatial information is already available, unconstrained ensemble generation followed by retrospective selection does not explicitly incorporate that information into the generation process. This motivates a complementary formulation in which target-specific spatial observations directly condition the conformational distribution.

The use of incomplete spatial information to constrain molecular structure is well established in structural analysis. For example, NMR structure determination combines chemical information with experimentally derived geometric restraints, including interatomic distance and orientational information, to restrict the set of compatible three-dimensional structures.^18,19^ Here, we investigate a distinct but conceptually related form of structural information: atom-aligned planar coordinates obtained from a projection of a particular three-dimensional conformer. Such a projection preserves metric relationships in the observed plane while leaving the out-of-plane coordinates unresolved; in the partial-observation setting, planar coordinates are additionally unavailable for a subset of atoms. These inputs are therefore fundamentally different from conventional two-dimensional chemical drawings, which primarily communicate molecular identity, connectivity, and stereochemical information rather than a metric projection of a specific conformational state.^20^ When a publication depicts a bound ligand without providing three-dimensional coordinates for that pose, visible atoms in the rendering can still be identified and calibrated to metric scale using their bonded separations. Because depth remains unobserved and multiple three-dimensional arrangements can be compatible with similar planar coordinates, recovering the target is not a unique two-dimensional-to-three-dimensional inversion problem. Instead, it can be formulated as conditional conformer generation under incomplete geometric constraints.

We introduce MolLift, a projection-conditioned generative framework that models three-dimensional molecular conformations from both molecular connectivity and masked planar observations of a target state. MolLift incorporates observed projection geometry through atom-level and atom-pair features within a conditional molecular flow model, enabling generation from either complete or partial target projections. We train models for complete projections and for mixed observation levels, and evaluate whether the supplied spatial information directs generation toward the intended conformer across small molecules and substantially larger, more flexible peptide fragments. GEOM-QM9 and GEOM-Drugs provide multi-conformer small-molecule benchmarks,^21^ while a peptide-fragment dataset partitioned by release date and sequence similarity at the source-chain level tests transfer to a different molecular size and flexibility regime. We additionally examine structural illustrations as a practical demonstration of projection-conditioned reconstruction. By combining incomplete planar structural information with learned molecular geometry, MolLift provides a route from partial structural observations to computationally actionable molecular models. The resulting candidates provide structural hypotheses for subsequent analysis when molecular connectivity, atom correspondence, and approximate planar geometry can be supplied.

## Experimental Section

### Problem Definition

MolLift addresses target-state conformer recovery when spatial information about a molecular structure is available as a complete or partial two-dimensional projection, but a directly usable three-dimensional coordinate model is unavailable (Figure 1a). The objective is to combine this projected information with molecular connectivity to generate three-dimensional candidates representing the conformational state of interest.

**Figure 1:**
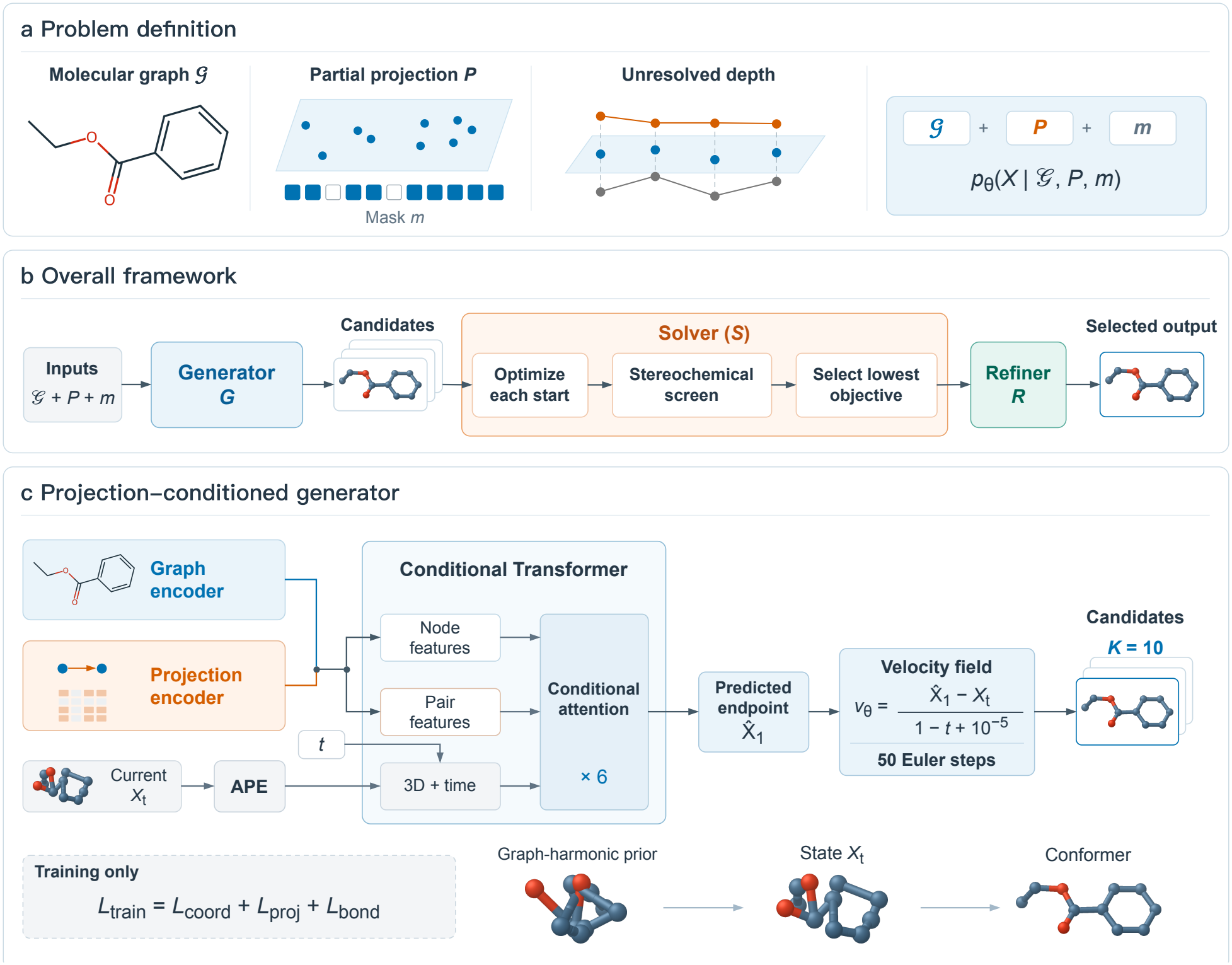
Overview of MolLift for projection-conditioned target-state conformer generation. **(a) Problem definition.** MolLift generates three-dimensional conformations conditioned on a molecular graph G, atom-aligned planar observations *P*, and an observation mask *m*. The projection constrains observed in-plane positions while leaving depth and unobserved coordinates unresolved. **(b) Overall framework.** Candidate conformers sampled by G are individually optimized and stereochemically screened by S, and only the eligible structure with the lowest Solver objective proceeds to R. **(c) Projection-conditioned generator.** Graph and masked projection features condition a Transformer that predicts the conformational endpoint *X̂*_1_. Absolute position embedding (APE) represents the evolving coordinates *X_t_*. The predicted endpoint defines a velocity field that transforms a graph-harmonic prior into candidate conformers. Training combines coordinate, projection, and bond-length losses. Repeated sampling yields ten candidates in the illustrated protocol. The depicted 2D structure and 3D models represent ethyl benzoate (hydrogens omitted), with the bottom row illustrating a single sampled trajectory.

Let *G* denote a molecular graph containing *N* atoms and specifying atom identities, bond connectivity, and available stereochemistry. The spatial input consists of atom-aligned planar coordinates *P_i_* ∈ ℝ^2^ and a binary observation mask *m_i_* ∈ {0, 1}, where *m_i_* = 1 indicates that the projected position of atom *i* is available. The planar coordinates describe an orthographic projection of the target conformation, with atom correspondence to the graph supplied as part of the input. We formulate reconstruction as conditional generation in equation (1),

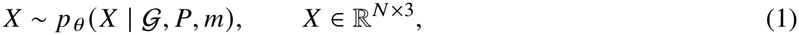

where *X* contains the three-dimensional coordinates of all atoms. The complete molecular graph provides chemical information for every atom, while the observed projection supplies target-specific spatial constraints. Together, these inputs guide inference of the out-of-plane coordinates and the positions of atoms without planar observations.

### Projection-Conditioned Generation and Candidate Processing

MolLift integrates a projection-conditioned Generator (G), a geometric Solver (S), and a force-field-based Refiner (R) within a unified workflow (Figure 1b). Given the molecular graph and observed projection, the Generator samples an ensemble of candidate conformers. In the default *G* + *S* + *R* workflow, the Solver optimizes each candidate against the observed planar positions and topology-derived local geometric restraints, after which the single stereochemically eligible structure with the lowest Solver objective is selected and passed to R for local relaxation. For ablation and comparison, we also evaluate G alone, the selected post-optimization structure prior to refinement (*G* + *S*), and a Solver-free branch (*G* + *R*, SI Section S6.5).

#### Generator: Projection-Conditioned Conformer Generation

The Generator uses a Transformer-based conditional flow model to integrate molecular connectivity with target-specific planar observations (Figure 1c). Molecular graph features encode atom identities, bond connectivity, and shortest-path relationships, while absolute position embedding (APE) maps the evolving three-dimensional Cartesian coordinates *X_t_* into atomwise representations for Transformer processing.^17^ Target-state information is introduced through a separate two-dimensional projection encoder. This encoder processes the observed planar coordinates *P* to construct atom-level Cartesian and polar features, together with atom-pair in-plane displacements and distances. These two-dimensional projection features condition node representations and pairwise attention, respectively. The observation mask suppresses projection contributions for unobserved atoms, and pairwise contributions are included only when both atoms are observed. Together with the flow time *t*, the graph, coordinate, and projection representations enable the network to predict the conformational endpoint *X̂*_1_ within an endpoint-prediction formulation of conditional flow training.^22^

During training, intermediate coordinates *X_t_* are constructed by interpolating between a centered graph-harmonic prior *X*_0_ and a reference conformer *X*_1_, with added Gaussian perturbations. The network predicts the endpoint *X̂*_1_ and is trained using the loss in equation (2),

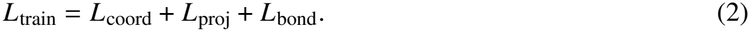

The coordinate term supervises three-dimensional reconstruction, the projection term penalizes deviations from the observed planar positions, and the bond term penalizes differences between predicted bond lengths and those in the training conformer. The three terms have unit coefficients but different normalizations: coordinate error is time-weighted and normalized per molecule, projection error is averaged over observed atoms, and bond error is averaged over valid bonds. Projection conditioning is soft; neither the loss nor inference hard-clamps generated coordinates to the observations. These objectives guide target-state recovery and local geometric consistency.

At inference, the predicted endpoint defines the velocity field in equation (3),

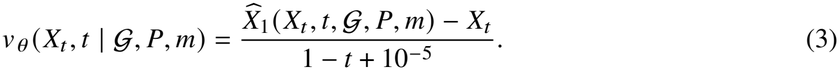

Integrating this field with 50 Euler steps transforms a sampled prior into a three-dimensional candidate. Repeated sampling produces alternative conformers conditioned on the same molecular graph and planar observations. The prior is not aligned to the target, and valid atoms are recentered after each integration step. Detailed feature definitions, loss normalizations, and training settings are provided in the Supporting Information (SI).

#### Solver: Geometric Optimization and Candidate Selection

The Solver performs a single optimization trajectory for each candidate, balancing planar reprojection error against restraints on bond lengths, bond angles, torsions, stereochemistry, planarity, and interatomic distances. Reference bond lengths and angles are assigned hierarchically from MMFF94s parameters for the input graph, falling back to UFF parameters and then topology-based estimates when force-field parameters are unavailable.^23,24^ Accordingly, target-state information enters exclusively through the observed planar positions, whereas all internal geometric reference values are independent of the target conformer. The full objective function, optimization schedule, and topology-derived restraints are detailed in the SI.

To enforce specified tetrahedral stereochemistry, a signed-volume restraint is derived directly from each center’s graph chiral tag and neighbor ordering, spanning all four neighbor triplets when four explicit neighbors are present and the sole explicit triplet when the fourth substituent is an implicit hydrogen. For double bonds with specified configurations, an additional orientational restraint enforces the relative placement of the two stereo-defining substituents.

Following optimization, each candidate is verified against all specified tetrahedral and double-bond configurations, and any inverted or indeterminate assignment disqualifies the structure. Among the remaining candidates with finite coordinates and a finite Solver objective, the workflow selects the lowest-objective conformer, breaking ties by generation order.

#### Refiner: Force-Field-Based Local Refinement

The selected conformer undergoes a single local relaxation with MMFF94s in Open Babel, falling back to UFF when required.^23–25^ Specifically, the Refiner relaxes hydrogen coordinates and applies conservative heavy-atom updates, rejecting any step that violates the acceptance tolerances or compromises previously verified stereochemistry. If no candidate passes stereochemical screening or the refined structure fails final stereochemical or numerical validation, the workflow reports a nonreturn without attempting a second candidate.

### Datasets

GEOM-QM9 and GEOM-Drugs^21^ served as the primary datasets for model training and comparison with existing conformer-generation methods, covering small organic molecules and larger drug-like compounds, respectively. We adopted the molecular partitions provided by GeoMol (split0)^12^ and sampled reference conformers within molecules during training. The curated evaluation subsets contain 998 molecules each, with 12,885 reference conformers for GEOM-QM9 and 103,966 for GEOM-Drugs. All reference conformers of the selected test molecules were retained without additional energy filtering. To examine model design choices, we additionally used QM9-Single,^26^ which provides one reference conformer per molecule and includes 13,083 test molecules for the ablation studies.

To evaluate transfer from small molecules to larger molecular systems, we constructed PDB-Pep, a peptide-fragment dataset derived from experimentally determined structures in the Protein Data Bank (PDB).^27^ Spanning peptides of 5–50 residues, the dataset comprises 174,063 training, 22,209 validation, and 14,975 test fragments obtained after temporal and sequence-based partitioning at the source-chain level. Test chains were restricted to entries released in 2023 or later and filtered to exclude exact matches to older chains as well as homologs sharing at least 30% sequence identity over 80% bidirectional coverage. All peptide termini were capped with acetyl and *N*-methylamide groups, and neutral residue templates were applied consistently during training and evaluation.

Because short sequence motifs can recur even across dissimilar parent chains, we applied an additional fragment-level screen for the peptide benchmark, excluding any test fragment of length *L* that matched a contiguous segment in the training or validation set within ⌊*L*/5⌋ insertions, deletions, or substitutions. From the resulting screened pool, 1,000 fragments originating from 884 source chains were sampled with stratification by fragment length and secondary structure (SI Section S2.2).

To complement these coordinate-derived benchmarks, we assembled a retrospective case-study set of 19 peptide illustrations drawn from 13 publications, prioritizing larger peptides and viewing angles in which individual atoms were clearly discernible. The set comprises nine linear peptides and ten peptides containing an interresidue ring. Using the MolLift annotation tool, an annotator mapped visible atoms in each illustration to the molecular graph defined by the SMILES string and recorded their pixel coordinates, leaving occluded or ambiguous atoms unassigned. Image scale was calibrated as the median ratio of visible bonded separations in pixels to graph-derived reference bond lengths in Å; for example, 35 visible bonds in the 8UHN rendering yielded a scale of 8.278 pixels/Å. The inputs for the illustrated 8UHN and 9GLX cases were annotated from figures published by Martyn et al.^28^ and Beyer et al.,^29^ respectively, and Table S1 compiles all source panels.

### Model Training

Models for QM9-Single, GEOM-QM9, and GEOM-Drugs were trained for 200 epochs using AdamW with a peak learning rate of 3 × 10^−4^ and an exponential moving average of model weights. To accommodate different levels of projection completeness, we adopted two training strategies. Full models were trained with complete projections, whereas Mixed models were exposed to varying observation levels by independently sampling a ratio from {0.3, 0.5, 0.8, 1.0} with equal probability for each molecule. Mixed-model checkpoints were selected using the mean validation loss across these observation ratios.

To extend the framework to peptide structures, PDB-Pep Full and Mixed models were initialized from their corresponding GEOM-Drugs checkpoints and fine-tuned for 30 epochs. During adaptation, peptide and GEOM-Drugs examples were mixed at a ratio of 75:25 to support learning of peptide conformations while retaining small-molecule modeling performance. Checkpoint selection further required the GEOM-Drugs validation loss to remain no more than 5% above its pre-transfer value. Additional training settings and hyperparameters are provided in the SI.

### Baselines and Evaluation Metrics

We evaluated MolLift in terms of conformer-ensemble quality, target-state recovery, and consistency with the supplied spatial observations. Graph-only baselines included RDKit ETKDGv3, torsional diffusion, DiTMC, ET-Flow, and molecular conformer fields (MCF).^14–17,30^

For ensemble evaluation, we adopted the sampling budget used in DiTMC,^17^ generating 2*n*_ref_ candidates for each molecule with *n*_ref_ reference conformers; for projection-conditioned MolLift, two candidates were generated per reference-specific projection and pooled by molecule, whereas an unconditioned control withheld all projections from the same weights. Ensemble quality was measured using coverage (COV) and matching error (MAT), each evaluated in recall and precision directions. Recall assesses how well the reference ensemble is reproduced, whereas precision assesses how well the generated conformers match the reference ensemble. COV measures the fraction of conformers with a match below a specified RMSD threshold, and MAT measures the mean nearest-conformer RMSD. Coverage was evaluated using RMSD thresholds of 0.5 Å for GEOM-QM9 and 0.75 Å for GEOM-Drugs, consistent with the thresholds used in DiTMC.^17^ Scores were aggregated at the molecule level; sampling and failure accounting are specified in the SI.

Target-state recovery was assessed directly against the reference conformer from which each projection was derived. Ten candidates were requested per target and analyzed across nested prefixes of the first *K* = 1, 2, 5, and 10 samples in generation order: first-sample RMSD quantifies single-draw accuracy, oracle best-of-*K* RMSD identifies the closest match among the first *K* candidates, and selected-output RMSD measures the accuracy of the conformer chosen without reference coordinates. For the *G* + *S* + *R* workflow, selected outputs were additionally compared against an offline eligible oracle (SI Section S3.1). Across evaluations, we report the number of returned structures, their mean RMSD, and the overall fraction of requests recovered within specified RMSD thresholds.

End-to-end matched-observation comparisons were performed with ten attempts per target on one target per molecule across two 989-molecule GEOM cohorts. Whereas MolLift conditioned on the planar projection during generation, ETKDGv3 and DiTMC sampled initial conformers solely from the molecular graph and incorporated the projection only at the Solver stage, where S preserved the orientation of MolLift candidates and rigidly aligned graph-only starts to the projection frame. All three initializers then underwent identical geometric optimization, stereochemical screening, objective-based selection, and single-candidate refinement. As an independent classical control, ETKDGv3 starts were aligned to the visible atoms, their observed *x*, *y* coordinates were held fixed, and the MMFF94s energy was minimized over the remaining degrees of freedom—only depth under complete projections, and all three coordinates of unobserved atoms under partial projections—selecting the lowest-energy converged conformer that satisfied stereochemical validation (SI Section S6).

Across GEOM, PDB-Pep, and the literature illustrations, heavy-atom RMSD was computed after least-squares alignment via translation and proper rotation.^31^ Symmetry-equivalent atom mappings were permitted for GEOM and the literature cases, whereas PDB-Pep evaluation enforced a fixed correspondence over experimental heavy atoms while excluding the five synthetic cap atoms. Fidelity to the planar input was quantified by the component-wise root-mean-square error (RMSE) across observed *x*, *y* coordinates. Intramolecular chemical and geometric validity was evaluated using the core PoseBusters suite (PB-core), covering bond lengths, bond angles, planarity, and steric clashes,^32^ supplemented by backbone torsion analysis for peptides.

Statistical uncertainty for comparisons in Figures 2–5 was quantified via paired 95% bootstrap confidence intervals (CIs) obtained by jointly resampling independent units—molecules, source chains, or literature cases—using 10,000 replicates (increased to 100,000 for cohorts of 19 or fewer units), with case-level analyses additionally repeated by resampling source publications. Two-sided paired permutation tests exchanged method labels within each independent unit, enumerating all permutations for up to 19 units and drawing 19,999 random permutations otherwise, with Holm adjustment applied within families of related comparisons (SI Section S3.5).

**Figure 2:**
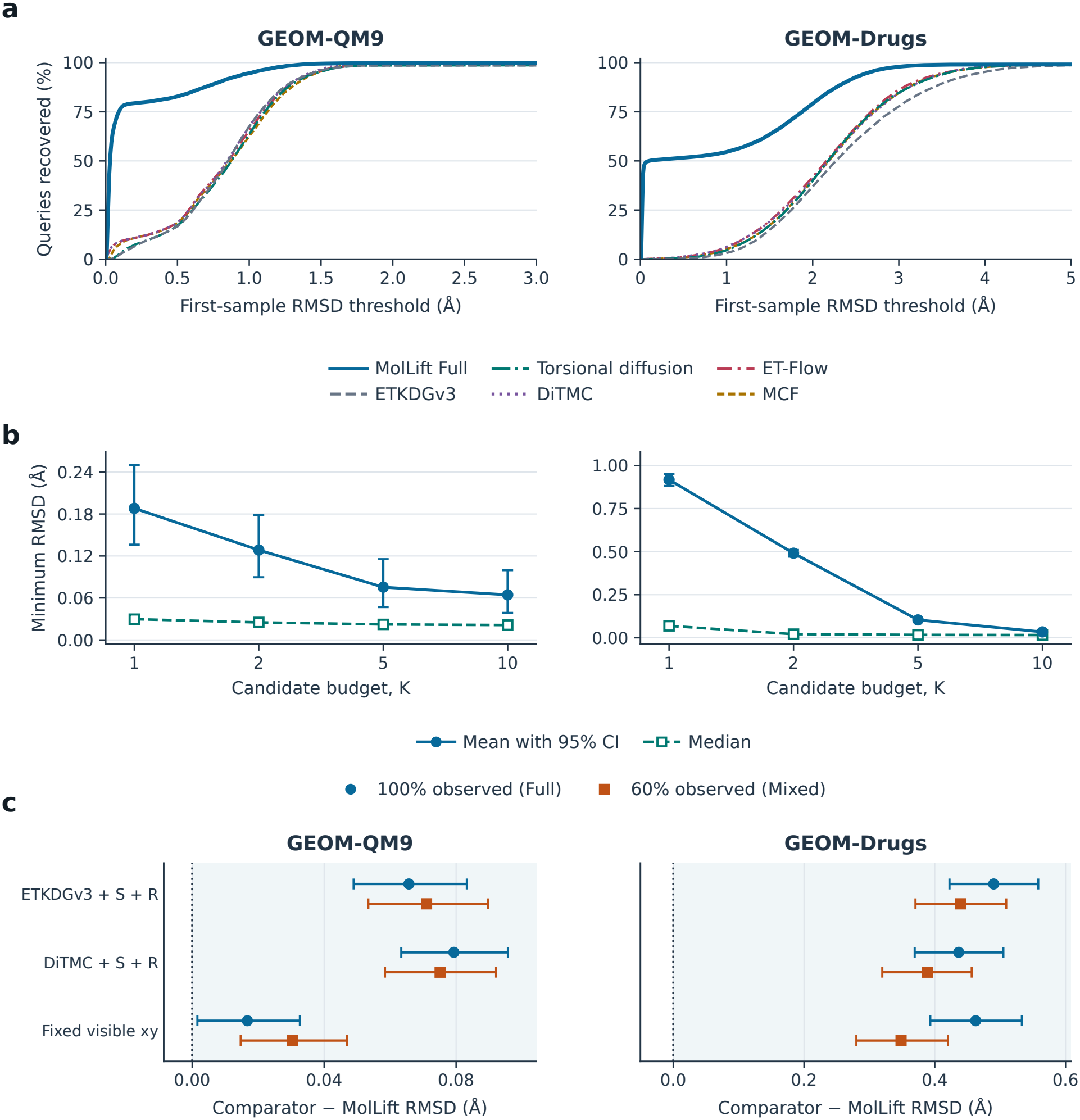
First-sample target recovery, sampling benefits, and matched-observation workflow performance on GEOM. **(a)** Fraction of 12,885 GEOM-QM9 and 103,966 GEOM-Drugs targets recovered at each RMSD threshold; Full receives each target-specific projection, whereas graph-only methods score a single first conformer against every reference of a molecule. **(b)** Mean and median minimum RMSD across the first *K* samples from Full over the 12,850 and 102,981 scorable targets. **(c)** Mean paired differences in selected-output RMSD across ten attempts per target (positive values favor MolLift), using Full at 100% and Mixed at 60% atom visibility; the fixed-*xy* control holds visible planar coordinates constant during force-field minimization. Error bars in (b,c) denote molecule-level 95% CIs.

## Results and Discussion

### Projection-Guided Target-State Recovery on GEOM

The GEOM experiments examined whether planar observations could guide generation toward a specified conformer among the alternative states of the same molecule. At the ensemble level, MolLift combined high reference coverage with low matching errors on both GEOM-QM9 and GEOM-Drugs (Table 1). Full and Mixed produced closely comparable results under complete observations, indicating that exposure to variable projection completeness during training preserved the ability to exploit complete inputs. With Mixed weights held fixed, supplying complete target projections increased mean recall coverage (COV-R) from 91.48% to 97.71% on GEOM-QM9 and from 60.39% to 96.04% on GEOM-Drugs. By contrast, Full— having been trained exclusively on complete projections—recovered virtually no reference conformers when all observations were withheld, whereas dedicated graph-only generators maintained substantial coverage. These conditioned ensemble scores therefore quantify the gain enabled when a projection is available for each reference conformer; corresponding precision metrics are reported in Figure S1 and Table S3.

**Table 1:**
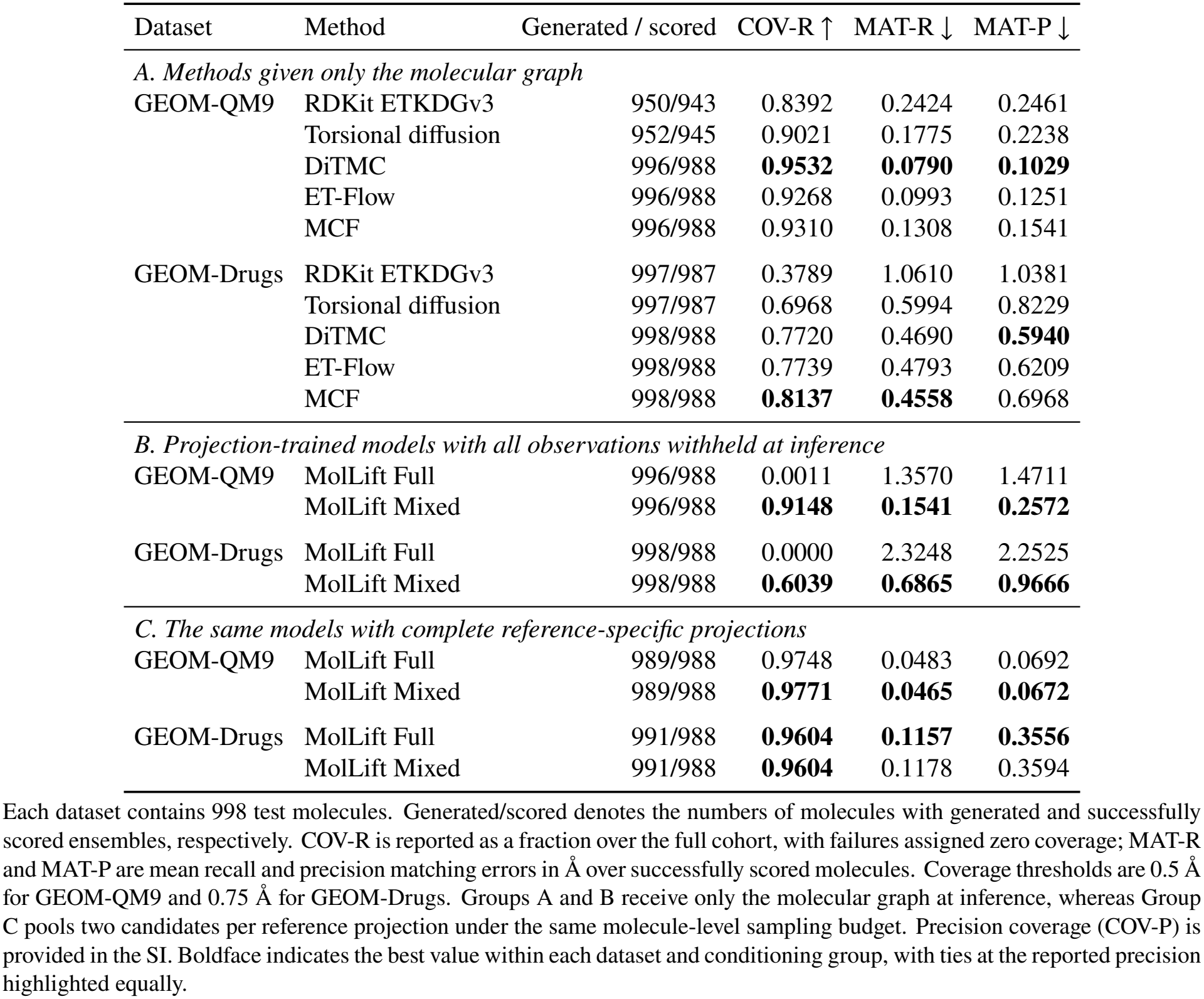
Ensemble recovery as a function of the information supplied at inference.

| Dataset | Method | Generated / scored | COV-R ↑ | MAT-R ↓ | MAT-P ↓ |
|---|---|---|---|---|---|
| *A. Methods given only the molecular graph* |  |  |  |  |  |
| GEOM-QM9 | RDKit ETKDGv3 | 950/943 | 0.8392 | 0.2424 | 0.2461 |
|  | Torsional diffusion | 952/945 | 0.9021 | 0.1775 | 0.2238 |
|  | DiTMC | 996/988 | **0.9532** | **0.0790** | **0.1029** |
|  | ET-Flow | 996/988 | 0.9268 | 0.0993 | 0.1251 |
|  | MCF | 996/988 | 0.9310 | 0.1308 | 0.1541 |
| GEOM-Drugs | RDKit ETKDGv3 | 997/987 | 0.3789 | 1.0610 | 1.0381 |
|  | Torsional diffusion | 997/987 | 0.6968 | 0.5994 | 0.8229 |
|  | DiTMC | 998/988 | 0.7720 | 0.4690 | **0.5940** |
|  | ET-Flow | 998/988 | 0.7739 | 0.4793 | 0.6209 |
|  | MCF | 998/988 | **0.8137** | **0.4558** | 0.6968 |
| *B. Projection-trained models with all observations withheld at inference* |  |  |  |  |  |
| GEOM-QM9 | MolLift Full | 996/988 | 0.0011 | 1.3570 | 1.4711 |
|  | MolLift Mixed | 996/988 | **0.9148** | **0.1541** | **0.2572** |
| GEOM-Drugs | MolLift Full | 998/988 | 0.0000 | 2.3248 | 2.2525 |
|  | MolLift Mixed | 998/988 | **0.6039** | **0.6865** | **0.9666** |
| *C. The same models with complete reference-specific projections* |  |  |  |  |  |
| GEOM-QM9 | MolLift Full | 989/988 | 0.9748 | 0.0483 | 0.0692 |
|  | MolLift Mixed | 989/988 | **0.9771** | **0.0465** | **0.0672** |
| GEOM-Drugs | MolLift Full | 991/988 | **0.9604** | **0.1157** | **0.3556** |
|  | MolLift Mixed | 991/988 | **0.9604** | 0.1178 | 0.3594 |

Each dataset contains 998 test molecules. Generated/scored denotes the numbers of molecules with generated and successfully scored ensembles, respectively. COV-R is reported as a fraction over the full cohort, with failures assigned zero coverage; MAT-R and MAT-P are mean recall and precision matching errors in Å over successfully scored molecules. Coverage thresholds are 0.5 Å for GEOM-QM9 and 0.75 Å for GEOM-Drugs. Groups A and B receive only the molecular graph at inference, whereas Group C pools two candidates per reference projection under the same molecule-level sampling budget. Precision coverage (COV-P) is provided in the SI. Boldface indicates the best value within each dataset and conditioning group, with ties at the reported precision highlighted equally.

Because neither Full nor Mixed had encountered empty observation masks during training, we repeated GEOM-QM9 Mixed training with a 10% probability of withholding the entire projection. Under zero-observation inference, this modification raised recall coverage from 91.48% to 92.68%. Evaluating the retrained model across 989 individual targets, supplying just 30% of the projected positions lowered mean first-sample RMSD from 0.492 to 0.248 Å, and providing complete projections further reduced it to 0.103 Å. Across all four nonzero training observation fractions, the original and retrained models differed by at most 0.0016 Å in mean first-sample RMSD (Table S5). These results indicate that input-distribution mismatch contributes to poorer performance in the absence of projections, and that modest whole-projection dropout improves graph-only generation with minimal impact on conditioned accuracy. Because target-state recovery from available projections is our primary focus, the original weights were retained for all remaining comparisons.

At the individual-query level, target-specific planar observations yielded substantial recovery even from a single draw: under complete projections, Full recovered 82.8% of GEOM-QM9 targets within 0.5 Å and 52.7% of GEOM-Drugs targets within 0.75 Å (Figure 2a).

Repeated sampling further expanded access to close target matches (Figure 2b). Across scorable queries, increasing the candidate budget from one to ten reduced mean minimum RMSD from 0.1881 to 0.0644 Å on GEOM-QM9 and from 0.9172 to 0.0340 Å on GEOM-Drugs; these oracle values establish how closely the Generator can approach the reference when the reference itself identifies the optimal candidate (Table S4). Nevertheless, reference-free candidate selection remained difficult even under complete projections; across all 989 GEOM-Drugs targets, mean RMSD was 0.786 Å for the selected output versus 0.098 Å for the offline eligible oracle (Table S12).

To isolate the contribution of the learned generator from that of the shared spatial input, we compared five workflows given identical visible atom positions and a ten-attempt budget (Table 2), using Full under complete projections and Mixed under partial projections for paired evaluation (Figure 2c). Across both datasets and both visibility levels, MolLift initialization achieved lower mean selected-output RMSD than DiTMC or ETKDGv3 initialization—reducing mean error relative to DiTMC by 0.079 Å on GEOM-QM9 and 0.437 Å on GEOM-Drugs under complete projections—with all eight comparisons against DiTMC and ETKDGv3 remaining statistically significant after Holm adjustment (Table S7). MolLift likewise outperformed the classical fixed-*xy* control: on GEOM-QM9, the reduction was modest under complete projections (0.017 Å, Holm-adjusted *p* = 0.0966) and widened to 0.030 Å at 60% visibility (adjusted *p* = 0.0012), whereas on the more complex GEOM-Drugs molecules, reductions reached 0.463 and 0.348 Å, respectively.

**Table 2:** Mean heavy-atom RMSD (Å) of selected structures and number returned at two levels of visibility.

|  | GEOM-QM9 |  | GEOM-Drugs |  |
| Workflow | 100% | 60% | 100% | 60% |
|---|---|---|---|---|
| Full *G* + *S* + *R* | **0.1224** (989) | 0.4441 (989) | **0.7864** (989) | 1.7712 (989) |
| Mixed *G* + *S* + *R* | 0.1299 (989) | **0.1552** (989) | 0.8251 (989) | **0.8860** (989) |
| DiTMC+*S* + *R* | 0.2017 (989) | 0.2304 (989) | 1.2230 (989) | 1.2744 (989) |
| ETKDGv3+*S* + *R* | 0.1867 (961) | 0.2248 (961) | 1.2772 (988) | 1.3263 (988) |
| Fixed visible *xy* | 0.1356 (955) | 0.1835 (957) | 1.2499 (983) | 1.2344 (983) |

Each workflow was allotted ten attempts across 989 targets per dataset; means are computed over returned structures (counts in parentheses), boldface marks the lowest mean per column, and paired differences are reported in Figure 2c.

### Transfer to Larger Peptide Conformations

Peptide adaptation extended projection-conditioned generation well beyond the small-molecule training regime. Under complete projections of the 1,000 screened test fragments, fine-tuning lowered mean first-sample RMSD by 0.201 Å for Full and 1.319 Å for Mixed, while producing substantially larger gains in mean oracle best-of-10 RMSD of 1.790 Å (95% CI 1.693–1.892) and 3.069 Å (2.919–3.223), respectively (Figure 3a). Both improvements persisted when related source chains were grouped into connected components for resampling (SI Section S7).

**Figure 3:**
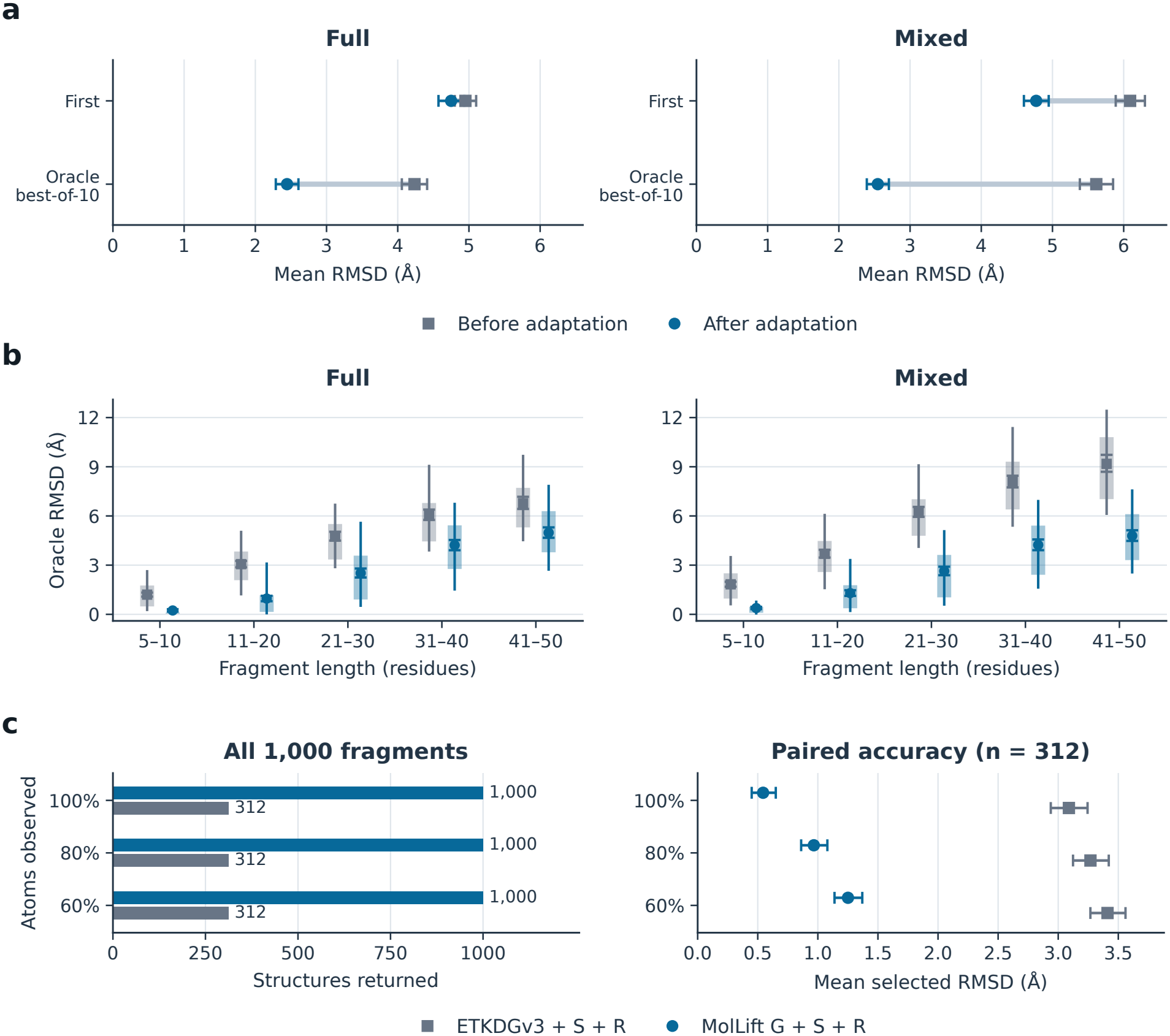
Transfer to peptide conformations and reconstruction accuracy under matched observations. **(a)** First-sample and oracle best-of-10 RMSDs before and after peptide adaptation across 1,000 fragments under complete projections. **(b)** Length-stratified oracle best-of-10 RMSDs for the same models, with inner and outer bands denoting the 25th–75th and 10th–90th percentiles. **(c)** Output return counts (left) and mean selected RMSDs across the 312 shared peptides at each visibility level (right), using S + R with ten attempts per initializer (MolLift employs Mixed for partial and Full for complete projections). Capped bars indicate 95% CIs for means obtained by resampling source chains; all RMSDs are computed over experimental heavy atoms without reflections.

Stratification by fragment length revealed a pronounced dependence on molecular size (Figure 3b): for the adapted Full model, the closest of ten candidates averaged 0.235 Å from the reference on 5–10-residue fragments versus 4.978 Å on 41–50-residue fragments, even though adaptation improved oracle recovery across all five length strata for both models (Table S8).

Fragment length also governed initialization feasibility in the end-to-end comparison (Figure 3c). Across ten attempts per target, ETKDGv3 produced at least one start for 312 of the 1,000 peptides—211 of 212 in the 5–10-residue group, one exceeding 20 residues, and none of the 364 beyond 30 residues (Figure S3)—and all 312 yielded final structures at every visibility level. Under complete projections on these 312 shared peptides, MolLift initialization achieved a mean selected RMSD of 0.544 Å versus 3.089 Å for ETKDGv3, while returning valid structures for all 1,000 fragments at an overall mean RMSD of 3.017 Å.

### Robustness to Partial Projections and Candidate Processing

Robustness to incomplete projections depended on how missing observations were represented during training. The cross-ratio evaluation on QM9-Single showed that Full performed well with complete inputs but deteriorated markedly when planar coordinates were withheld (Figure 4a). Mixed largely avoided this mismatch and approached the performance of separately trained, ratio-matched specialists across the tested observation levels, with a modest loss of accuracy at complete observation. At 30% visibility on QM9-Single, mean first-sample RMSD was 1.560 Å for Full versus 0.582 Å for Mixed, compared with 0.0285 and 0.0356 Å under complete observations. In an ablation of coordinate representations and training schedules, mean first-sample RMSD fell from 0.8833 Å with the graph alone to 0.0275 Å with complete projections during training and testing (Figure 4b and Table S6), confirming that Mixed enables a single model to handle diverse observation levels.

**Figure 4:**
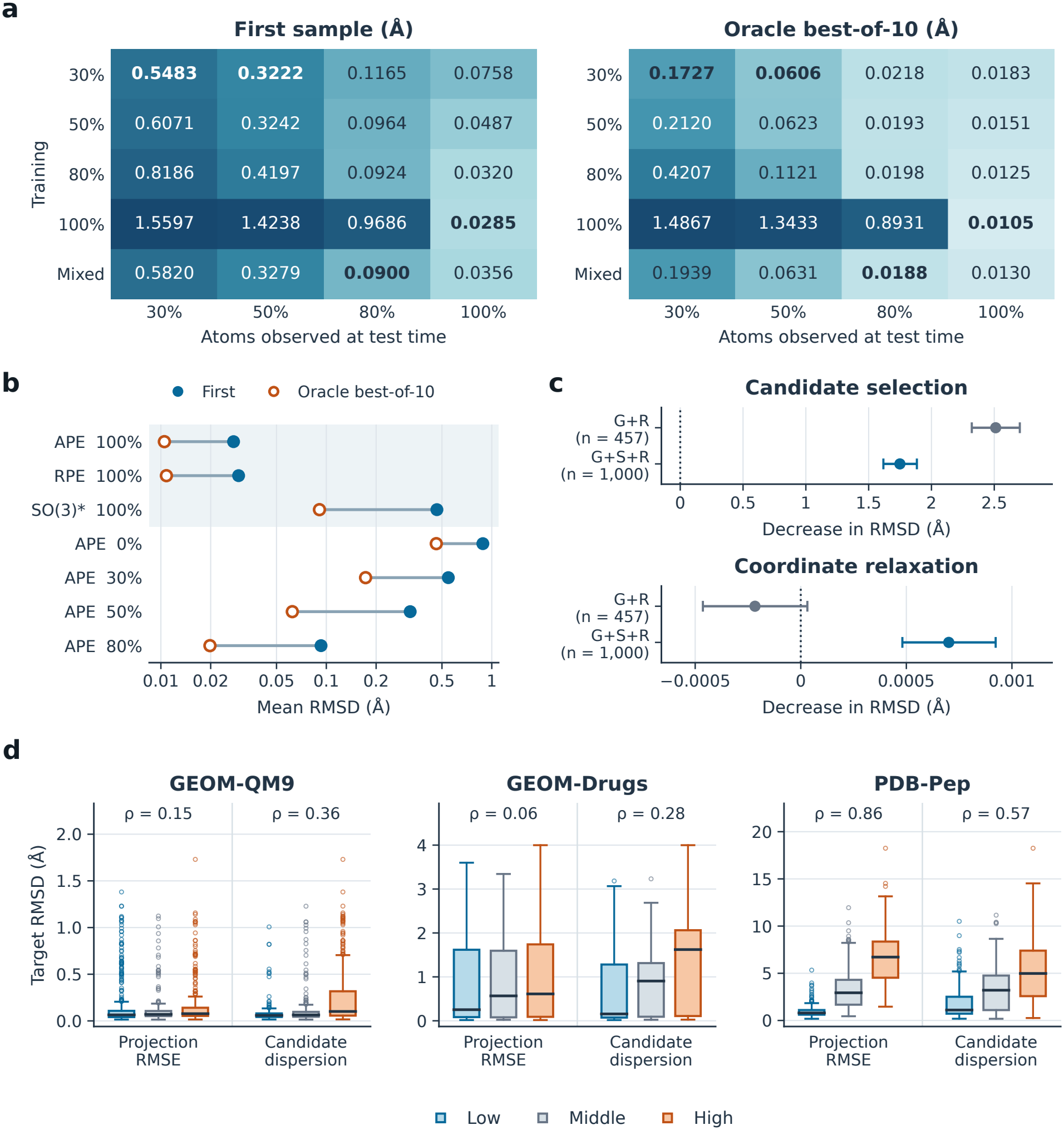
Robustness to incomplete observations and the contributions of downstream processing. **(a)** Mean first-sample and oracle best-of-10 RMSDs across 13,083 QM9-Single molecules on a shared logarithmic color scale, with boldface marking the column minimum. **(b)** First-sample and oracle means for seven architectural and training settings on the same test set; SO(3)* used a distinct four-GPU batch configuration (Table S6). **(c)** Effects of candidate selection (comparing the first and selected candidates prior to R, after S where applicable) and coordinate relaxation (tracking the selected candidate through R) for Full under complete peptide projections, with paired 95% CIs. **(d)** Target RMSD stratified by validation-derived tertiles of projection RMSE and candidate dispersion for Mixed *G* + *S* + *R* at 60% visibility; boxes span quartiles with median lines and whiskers extend to the last point within 1.5 interquartile ranges, while Spearman *ρ* is computed over continuous values.

In end-to-end peptide reconstruction, Mixed *G* + *S* + *R* returned a structure for all 1,000 fragments at every visibility level, with mean selected RMSD rising from 3.054 to 3.265 and 3.593 Å as visibility fell from 100% to 80% and 60%. On the 201 peptides also returned by Mixed *G* + *R* at 60%, adding S lowered mean RMSD from 0.854 to 0.824 Å (Table S9) while chiefly correcting local stereochemical inversions to expand output availability across the full cohort. Dissecting post-generation stages for Full under complete projections showed that selection drove nearly all global RMSD improvement (Figure 4c): mean RMSD fell from 4.766 Å for the first post-Solver candidate to 3.018 Å after stereochemical screening and objective-based selection across the 1,000 peptides, whereas R reduced the mean by less than 0.001 Å.

Two reference-free inference diagnostics offered partial indicators of reconstruction quality (Figure 4d). At 60% visibility, peptide target RMSD correlated positively with both final projection RMSE (Spearman *ρ* = 0.86) and the dispersion of eligible post-Solver candidates (*ρ* = 0.57), defined as their median pairwise heavy-atom RMSD and stratified by independent validation cutoffs. Even in the low-dispersion group, however, 105 of 335 predictions exceeded 2 Å from the reference, showing that while these signals flag higher-risk regimes, neither guarantees single-structure accuracy.

### Stereochemical Fidelity and Local Geometry

Because inversion at a single stereocenter can be masked by global RMSD, we tracked the first candidate through S to separate local repair from candidate reselection (Figure S2). At 60% visibility, 922 of the 1,000 first samples from peptide Mixed contained both correct and inverted centers; S restored all specified configurations in 920 of them, whereas R directly corrected none. Under complete projections, 152 of the 1,000 first samples from Full initially preserved all peptide stereocenters, rising to all 1,000 after S; across ten candidates, *G* + *S* + *R* thus returned a stereochemically valid conformer for every peptide versus 457 for *G* + *R* (Tables S9 and S10).

Double-bond stereochemistry was likewise preserved on GEOM-Drugs, where 108 targets specified 114 double-bond configurations: under complete projections, 1,050 of 1,080 raw candidates maintained all specified configurations, and Full *G* + *S* + *R* returned a conformer retaining all 114 configurations for every target.

Preserving specified stereochemistry does not ensure broader local geometric validity: under complete projections, 92.0% of Full *G* + *S* + *R* outputs on GEOM-QM9 and 99.8% on GEOM-Drugs passed PB-core (individual checks in Table S11).

On PDB-Pep under complete projections, all 1,000 conformers selected by Full passed PB-core before and after R, with heavy-atom refinement displacements averaging 0.031 Å RMSD and outliers among 22,722 backbone *ϕ*, *ψ* pairs falling from 4,445 to 4,112. Because 358 of the 364 experimental references longer than 30 residues also passed PB-core, structures satisfying local bond, angle, planarity, and clash criteria can still exhibit unusual backbone conformations.

Evaluating accuracy and local geometry jointly, we counted requests yielding outputs passing PB-core within 2 Å of the peptide reference: under Mixed at 60% and 80% visibility and Full at 100%, *G* + *S* + *R* met both criteria for 404, 450, and 499 of 1,000 requests, respectively, versus 104, 165, and 380 for *G* + *R*.

### Reconstruction from Published Structural Illustrations

Unlike synthetic GEOM and PDB-Pep projections—where unmasked atoms retain exact planar coordinates— published renderings can occlude neighboring atoms together and require manual estimation of both visible positions and scale.

We used PDB-Pep Mixed *G* + *S* + *R* as the primary configuration for these illustrations because all targets were peptides with varying visibility, and evaluated all six checkpoints across three workflows on the same annotations (Tables S14 and S15). Among the 12 configurations returning all 19 cases, PDB-Pep Mixed *G* + *S* + *R* achieved the lowest mean RMSD at 2.538 Å (95% CI 2.038–3.092 by case; 1.999–3.197 by publication).

Within this workflow, expanding the budget from one to ten candidates lowered mean selected RMSD from 3.026 to 2.538 Å, whereas the offline eligible oracle reached 2.002 Å, leaving a 0.536 Å selection gap (95% CI 0.213–0.916, Figure 5a).

**Figure 5:**
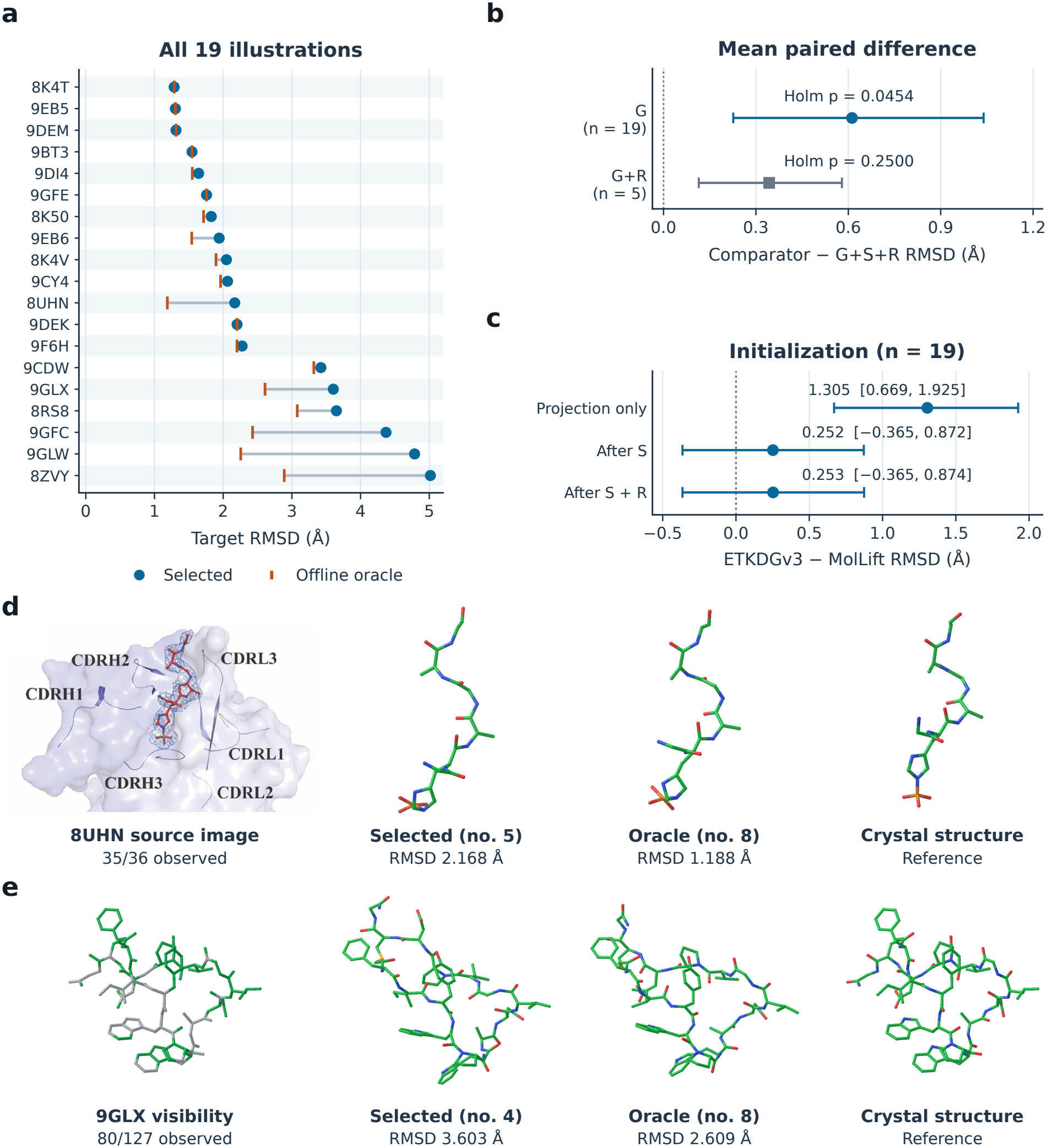
Conformation reconstruction from literature images. **(a)** Selected-output and offline eligible oracle RMSDs across ten candidates per case for PDB-Pep Mixed *G* + *S* + *R*. **(b)** Mean paired RMSD reductions relative to G alone or strictly screened *G* + *R*, shown with 95% CIs and case-level Holm-adjusted paired permutation tests. **(c)** Mean paired RMSD differences (ETKDGv3 minus MolLift) across the 19 cases after projection-only ranking, Solver optimization and selection, and single-candidate refinement, with 95% CIs. **(d)** Reconstruction of 8UHN; the source rendering is cropped from Figure 3C of Martyn et al.^28^ (© 2025 the authors, CC BY 4.0). **(e)** Reconstruction of 9GLX, with observed (green) and occluded (gray) atoms mapped onto the reference structure. Each row in (d,e) compares the selected prediction, offline closest eligible candidate, and crystallographic reference from a common viewpoint.

Stereochemical optimization was essential for these image-derived inputs: only 7 of 190 raw PDB-Pep Mixed candidates initially preserved all specified tetrahedral configurations, whereas all 190 passed after S. In Figure 5b, *G* + *S* + *R* lowered RMSD relative to G alone (adjusted *p* = 0.0454 by case; 0.0586 by publication), while on the five cases also returned by strictly screened *G* + *R*, the lower mean RMSD for *G* + *S* + *R* was not significant (adjusted *p* = 0.25).

Given the same annotations and ten attempts per case, ETKDGv3 generated 176 of 190 starts versus all 190 for MolLift. Under rigid alignment and projection-only ranking, MolLift outperformed ETKDGv3 (3.404 vs 4.709 Å; paired advantage 1.305 Å, 95% CI 0.669–1.925, Holm-adjusted *p* = 0.0051; Figure 5c). Identical Solver optimization and selection narrowed this difference to 0.252 Å, and single-candidate refinement left it at 0.253 Å (95% CI −0.365 to 0.874, adjusted *p* = 0.891); both workflows preserved all 202 specified tetrahedral configurations and passed PB-core across all 19 cases.

Representative cases underscore the persistence of depth ambiguity and selection error (Figure 5d,e). For 8UHN, where 35 of 36 heavy atoms were visible and inference centered primarily on depth recovery, the selected conformer fit the planar projection better than the closest eligible candidate yet deviated further from the crystal structure (2.168 versus 1.188 Å), illustrating that depth uncertainty persists even under nearly complete projections. A similar trade-off arose for the larger, more heavily occluded 9GLX structure (80 of 127 heavy atoms visible), where the selected conformer again achieved closer planar agreement but incurred an RMSD of 3.603 Å compared with 2.609 Å for the offline oracle (Table S15). Across the cohort, the largest selected error occurred for 8ZVY (5.016 Å, with 82 of 107 heavy atoms visible). Across all 19 illustrations, reconstruction RMSD exhibited only weak monotonic correlations with the fraction of visible heavy atoms (Spearman *ρ* = −0.322) and total heavy-atom count (*ρ* = 0.273, Figure S5).

Sensitivity to manual annotation was assessed on the 19 illustrations by having two annotators label each figure three times, with peptide-adapted Mixed *G* + *S* + *R* returning structures for all 114 inputs. Across jointly marked atoms, inter-annotator planar disagreement averaged 0.787 Å RMSD and scale estimates differed by 4.49% on average; under matched seeds, reconstructions differed by 1.829 Å mutually and by a mean absolute difference of 0.628 Å in error against the experimental structure (95% CI 0.427–0.857, Table S16). Without the original viewing geometry, total error cannot be partitioned into annotation versus model contributions.

To isolate localization and scale sensitivity, we perturbed each factor independently at fixed viewing directions and seeds across 1,000 targets per dataset (Figure S4 and Table S13). Under complete visibility, 5-pixel per-axis Gaussian noise raised mean peptide RMSD for Mixed *G* + *S* + *R* by 0.908 Å (95% CI 0.810– 1.010), and 10-pixel noise reduced peptides recovered within 2 Å from 488 to 72. Under- or overestimating pixels per Å by 20% raised mean peptide RMSD by 0.872 and 1.179 Å, respectively, whereas randomly masking 40% of atoms at exact coordinates raised it by 0.540 Å (95% CI 0.422–0.655).

### Computational Cost

With model weights held resident in memory, MolLift generated ten candidate conformers in a median wall-clock time of 0.496 s per molecule on GEOM-QM9 and 0.813 s on GEOM-Drugs (Table S17). On matched hardware, generation was faster than ET-Flow and MCF on both datasets, and faster than DiTMC on GEOM-QM9. Aside from ET-Flow and MCF, all evaluated generators achieved median generation times below 1 s per molecule on both datasets. Including Solver optimization, selection, and single-candidate refinement, estimated median end-to-end times for ten candidates reached 2.352 and 5.121 s per molecule, respectively, with geometric optimization dominating the total runtime (Table S18).

## Conclusions

MolLift integrates molecular connectivity with complete or partial planar observations to recover target-state three-dimensional conformations, using visible in-plane coordinates to guide inference of both out-of-plane depth and the positions of hidden atoms.

Under complete synthetic projections, the closest of ten candidates attained mean RMSDs below 0.1 Å on both GEOM benchmarks, although reliably identifying that conformer without reference coordinates remains challenging. On the peptide benchmark, MolLift achieved a lower mean selected RMSD than ETKDGv3 initialization across the 312 shared targets while returning valid structures for many more peptides. Mixed-visibility training accommodated varying observation completeness, and fine-tuning on PDB-Pep extended the framework to larger peptides; downstream, Solver optimization corrected local stereochemical inversions, whereas force-field refinement reduced backbone torsion outliers with minimal effect on global RMSD.

Evaluation on 19 published structural illustrations demonstrates how planar geometric cues from the chemical literature can guide three-dimensional reconstruction. Given molecular connectivity and manually marked atom positions, MolLift converts two-dimensional renderings into coordinate models that can serve as starting hypotheses for spatial inspection and further modeling when original coordinates are unavailable. This application requires a rendering of a specific three-dimensional conformation, as conventional chemical drawings lack equivalent spatial information. However, because case selection favored clear views with readily identifiable atoms and neither viewpoint nor image quality was varied systematically, our retrospective evaluation may overestimate accuracy under more challenging conditions, such as severe occlusion, low resolution, or substantial annotation errors.

On the peptide benchmark, both lower projection errors and closer agreement among candidate conformers were associated with lower three-dimensional reconstruction errors. When the target structure is unavailable, these two indicators can help users assess reconstruction reliability. In particular, comparing alternative conformers that fit the same projection well may help identify regions where the three-dimensional structure remains uncertain. For reconstructions from published illustrations, these assessments can be complemented by checking atom annotations and scale calibration, as systematic input errors may affect multiple candidates in a similar way.

Future work will focus on robustness to sparse or noisy observations, reference-free candidate selection, and local reliability estimation. Extending automated image analysis beyond conventional 2D diagram parsers (such as OSRA and DECIMER)^33,34^ to locate and map atoms in rendered views could further reduce annotation effort, broadening the reuse of published structural information in molecular modeling and design.

## Supporting Information

Dataset construction, model training, stereochemical checks, candidate selection, matched comparisons with uncertainty estimates, annotation and perturbation analyses, computational costs, and sources and results for all 19 illustrations (PDF)

## Data and Software Availability

MolLift is publicly available under the MIT license at https://github.com/wangy9711/MolLift-release. The software archive includes the six primary models, tools for preprocessing, annotation, inference, and evaluation, and reference training scripts (release v2.0, commit 1d85d0fab784837abbd6616936eb7119439cd37a). The companion data archive (DOI: 10.5281/zenodo.25555992) contains additional model weights, PDB-Pep structures and splits, literature annotations, predictions, and numerical summaries. Original GEOM reference data can be obtained from their primary sources^17,21^ using the archived indices and checksums, and dataset construction, evaluation cohorts, and illustration sources are documented in the SI.

## Author Information

### Corresponding Authors

Xin Gao —. Shiwei Sun —.

## Notes

Wenhao Ji is an employee of Syneron Bio Beijing Co., Ltd., and Weihuan Zeng is an intern at the same company. The other authors declare no competing interests.

## Acknowledgments

This work was supported by the Prevention and Control of Emerging and Major Infectious Diseases–National Science and Technology Major Project (Grant No. 2025ZD01901000); the King Abdullah University of Science and Technology (KAUST) Office of Research Administration (ORA) under Award No RGC/3/6655-01-01, URF/1/6713-01-01, URF/1/6993-01-01, URF/1/7452-01-01, RGC/3/6295-01-01, Center of Excellence for Smart Health (KCSH), under award number 5932, and Center of Excellence on Generative AI, under award number 5940.

We thank Michael Poss, Prasanna Sivaprakasam, and Yun-Hsuan Kuo of Syneron Bio Beijing Co., Ltd. for helpful discussions and suggestions on the design of the MolLift algorithm.

We used ChatGPT (OpenAI) and Gemini (Google) to assist with code development and language editing during manuscript preparation and revision. We reviewed and verified all AI-assisted code and text and take full responsibility for the final content.

