## Supplementary material for "MolLift: Target-State 3D Conformer Generation under Partial 2D Projection Constraints": SI

[*]Xin Gao (xin.gao@kaust.edu.sa) and Shiwei Sun (dwsun@ict.ac.cn), corresponding authors.


#### Contents



- **S1 Projection-Conditioned Generator** S2
- **S2 Dataset Construction and Model Training** S3
- **S3 Evaluation Protocols** S6
- **S4 Ensemble and Target Recovery on GEOM** S8
- **S5 Generator Design on QM9-Single** S12
- **S6 Candidate Processing and End-to-End Reconstruction** S13
- **S7 Peptide Adaptation and Initialization** S17
- **S8 Accuracy, Stereochemistry, and Local Geometry** S19
- **S9 Candidate Selection and Reliability** S21
- **S10 Sensitivity to Projection Errors** S22
- **S11 Reconstruction from Published Structural Illustrations** S24
- **S12 Computational Cost** S28
- **References** S29

### S1 Projection-Conditioned Generator

#### S1.1 Coordinate Representation and Observation Masks

MolLift represents a target conformation by its molecular graph, atom-aligned planar coordinates, and an observation mask. Coordinates are expressed in Å. For coordinate-derived benchmarks, each complete conformer was centered and randomly rotated before projection onto the first two Cartesian axes. The observation mask was applied after this transformation, so partial observations retain the scale and origin of the complete conformer. Literature-image inputs were instead centered on the observed atoms and calibrated from visible bonds.

For $N$ eligible atoms and an observation fraction $0 < r < 1$, we selected $\max(1, \mathrm{round}(rN))$ atoms uniformly without replacement. Fractions zero and one correspond to no observations and complete observations, respectively. Eligible atoms comprise explicit hydrogens as well as heavy atoms in QM9 and GEOM, and the modeled heavy atoms and five cap atoms in PDB-Pep. Paired processing comparisons use masks determined by query identity and random seed. The distinction between observation and scoring atom sets is detailed in Section S3 and Table S2.

#### S1.2 Molecular and Projection Features

The Generator integrates molecular connectivity, evolving three-dimensional coordinates, and observed two-dimensional projections through a Transformer with six layers, a hidden dimension of 256, and eight attention heads. Atom features encode chemical identity and the tetrahedral tag, if specified in the graph. Bond and shortest-path features encode graph relationships. Bond features have five channels across all datasets. Atom features have 64 channels for QM9-Single and 72 for GEOM and PDB-Pep. The expanded representation accommodates the broader range of atom types in GEOM, particularly GEOM-Drugs, and is retained during peptide adaptation. Absolute position embedding (APE) represents the evolving three-dimensional coordinates.[1]

The projection encoder introduces Cartesian and polar features $(u, v, \rho, \sin\phi, \cos\phi)$ and an indicator that distinguishes atoms from padding. Pairwise features comprise the in-plane displacement $(\Delta u, \Delta v)$ and distance $d_{2D}$. Atom-level projection features are masked when the corresponding position is unobserved, while chemical graph features remain available for all modeled atoms. Pairwise projection features contribute only when both atoms are observed. The resulting representations condition node states and pairwise attention.

#### S1.3 Flow Training and Sampling

The prior $X_0$ is sampled from a centered graph-harmonic distribution. We remove the translation mode and any mode whose eigenvalue is below $10^{-4}$ of the sum of the graph-Laplacian eigenvalues. We scale each retained mode by the inverse square root of its eigenvalue. The prior is sampled independently of the target orientation. For a reference conformation $X_1$, time $t \sim \mathcal{U}(0, 1)$, and standard Gaussian noise $\varepsilon$, we form the intermediate state in eq (S1),

$$X_t = (1 - t)X_0 + tX_1 + 0.08\varepsilon, \tag{S1}$$

followed by centering over valid atoms. The network predicts the endpoint $\widehat{X}_1$ using conditional flow training.[2] For a batch of $B$ molecules, eq (S2) averages the time-weighted coordinate loss over molecules,

$$L_{\mathrm{coord}} = \frac{1}{B} \sum_b \frac{1}{3N_b} \sum_i \frac{\|\widehat{X}_{1,bi} - X_{1,bi}\|^2}{[1 - \min(t_b, 0.95) + 10^{-4}]^2}. \tag{S2}$$

The projection loss averages the squared planar distance $\|\widehat{X}^{xy}_{1,bi} - P_{bi}\|^2$ over observed atoms across the batch, with zero contribution when no atoms are observed. The bond loss averages the squared difference between predicted and reference bond lengths over valid bonded pairs. Equation (S3) combines these terms,

$$L_{\text{train}} = L_{\text{coord}} + L_{\text{proj}} + L_{\text{bond}}. \tag{S3}$$

All three terms have unit coefficients. The coordinate term is normalized per molecule and weighted by time, whereas the projection and bond terms are normalized by their respective numbers of observations. Training bond targets are measured from the training conformer. No projected-pair-distance loss is applied.

At inference, 50 Euler steps integrate $v = (\widehat{X}_1 - X_t)/(1 - t + 10^{-5})$, with valid atoms recentered after each step. Projection information enters solely through the learned conditioning features: the explicit projection-guidance interpolation coefficient is set to zero, and generated coordinates are never hard-clamped to observed positions. Independent draws from the prior yield alternative candidates for a given input. Because random draws and graph-Laplacian eigenvectors can vary slightly across hardware platforms even under a fixed seed, the archived starting conformations are provided in generation order; even from identical starts, minor numerical differences during optimization can alter candidate selection, so all reported metrics use the archived coordinates and selection records.

### S2 Dataset Construction and Model Training

#### S2.1 Small-Molecule Datasets

QM9-Single[3] provides one reference conformation per molecule. Its test set contains 13,083 molecules for the Generator design study. For GEOM-QM9 and GEOM-Drugs,[4] we used the GeoMol `split0` partition and its fixed benchmark subset of 1,000 molecules per dataset.[5] The remaining test molecules were not used for training or model selection. After preprocessing, the training and validation sets contained 106,344 and 13,294 molecules for GEOM-QM9 and 242,077 and 30,338 for GEOM-Drugs. During training we sampled uniformly from each molecule’s reference conformers.

Before evaluation, we excluded two GEOM-QM9 molecules with disconnected components and two GEOM-Drugs molecules for which we could not establish a consistent atom mapping between the input graph and the reference conformations. This left 998 molecules in each dataset. All reference conformers of these molecules were retained without further energy filtering, yielding 12,885 QM9 and 103,966 Drugs references. Topology-compatible atom mappings were resolved for each reference representation rather than assuming a common atom order across all conformers.

#### S2.2 Peptide Fragments

PDB-Pep was constructed from PDB[6] X-ray and cryo-electron microscopy structures with reported resolution no worse than 3 Å. Structure processing used Gemmi 0.7.5 and mkdssp 4.2.2, with standard residue handling and MSE-to-MET normalization. Fragments contain 5–50 residues and synthetic ACE/NME caps. Experimental heavy atoms are retained as a separate scoring set.

Partitioning was performed at the source-chain level before fragment extraction. Pre-2023 chains were clustered with MMseqs2 18.8cc5c[7] using a minimum sequence identity of 0.30, coverage of 0.80, bidirectional coverage mode 0, and connected-component cluster mode 1. Chains from the same PDB entry and exact sequence matches were connected before assigning training and validation components. Candidate test chains released from 2023 onward were searched against the entire pre-2023 pool at sensitivity 7.5. A candidate was excluded if a match satisfied both the identity and coverage criteria, or if its sequence exactly matched an older chain. The remaining test candidates were clustered and representative chains retained.

The source partitions contain 339,161 training, 37,684 validation, and 4,731 test chains before fragment extraction. Construction and filtering yield 174,063, 22,209, and 14,975 fragments from 126,656, 16,075, and 4,211 distinct source chains, respectively.

Standard RDKit residue templates were applied throughout training and evaluation, assigning neutral carboxylic acids to Asp and Glu, a neutral amine to Lys, neutral guanidine to Arg, and the neutral N$\varepsilon$2–H tautomer to His, while five synthetic heavy atoms completed the acetyl and *N*-methylamide caps. These fixed graph definitions do not model environment-dependent protonation equilibria in the native complexes.

**Fragment-level separation.** Because a short test peptide can still occur inside a dissimilar training chain, we searched each test fragment of length $L$ against all contiguous subsequences of the training and validation fragments, defining a match as an edit distance of at most $\lfloor L/5 \rfloor$ insertions, deletions, or substitutions. Among the 1,000 originally sampled fragments, 139 matched the training set and three matched only the validation set, comprising 49 exact matches and 93 additional edit-distance matches; among the 47 exact training matches, 26 aligned to a matching segment with backbone RMSD within 1 Å.

Retaining the 858 unmatched fragments, we drew 142 replacements from the remaining test pool within the same length and secondary-structure strata while excluding all 27 PDB entries considered for the illustration study. A repeat search confirmed no remaining matches at the stated threshold across the final 1,000 fragments (originating from 884 chains across 845 PDB entries), which serve as the peptide benchmark throughout.

##### S2.3 Selection and Sources of Published Illustrations

We compiled 106 sets of peptide structures, published structural illustrations, and corresponding SMILES strings from reports of protein–peptide complexes whose PDB entries were first released between January 1, 2025, and June 24, 2026. Case selection retrospectively favored larger peptides and renderings in which individual atoms were readily identifiable; for example, only 31 of 128 heavy atoms could be marked in the illustration of 9E7A.[8]

Of the 27 cases passing this initial visual screen, we audited molecular graphs, experimental structures, stereochemical consistency, and depicted sequence coverage, excluding eight cases: 24HS[9] (local bonding discrepancy in residue SOQ preventing a complete heavy-atom match), 24HT[9] and 9GF9[10] (one stereocenter inverted between the reference coordinates and input SMILES), 8ZEB[11] (two specified stereocenters unresolved in the reference coordinates), 9DEL[12] (an abnormally long 2.594 Å S–C macrocycle-closing bond failing the bond-length check), 9GFI[10] (no stereocenters specified in the input SMILES), and 8VLF[13] and 9E0V[14] (five-residue segments—Arg8–Gly12 of chain P and Gly1–Lys5 of chain B, respectively—omitted from the illustrations, as identified after reconstruction). The 19 retained cases from 13 articles comprise nine linear peptides and ten containing interresidue rings, including two stapled peptides. None of the 19 PDB entries appeared in the training, validation, or 1,000-fragment benchmark sets. Table S1 lists the source publication and figure panel for each retained illustration.

**Table S1:** Source article DOIs and original figure panels for the 19 literature-derived reconstruction cases.

| PDB ID | Article DOI | Original figure panel |
| --- | --- | --- |
| 8K4T | 10.1038/s42003-025-09285-0[15] | 3A |
| 8K4V | 10.1038/s42003-025-09285-0[15] | 3B |
| 8K50 | 10.1038/s42003-025-09285-0[15] | 3C |
| 8RS8 | 10.1038/s41467-025-60817-y[16] | 2C |
| 8UHN | 10.1038/s42004-025-01768-9[17] | 3C |
| 8ZVY | 10.1038/s42003-025-08138-0[18] | 4B |
| 9BT3 | 10.1021/acsinfecdis.4c00798[19] | 5A |
| 9CDW | 10.1038/s41467-025-60279-2[20] | 2e |
| 9CY4 | 10.1016/j.jbc.2025.108484[21] | 3C |
| 9DEK | 10.1016/j.str.2025.01.021[12] | 3E |
| 9DEM | 10.1016/j.str.2025.01.021[12] | 3C |
| 9DI4 | 10.1021/acs.jmedchem.5c00365[22] | 4C |
| 9EB5 | 10.1016/j.jbc.2025.110253[23] | 4C |
| 9EB6 | 10.1016/j.jbc.2025.110253[23] | 4E |
| 9F6H | 10.1038/s41467-025-60907-x[24] | 8d |
| 9GFC | 10.1002/anie.202416348[10] | 5b |
| 9GFE | 10.1002/anie.202416348[10] | 5c |
| 9GLW | 10.1038/s41467-025-65844-3[25] | 1B, second subpanel |
| 9GLX | 10.1038/s41467-025-65844-3[25] | 1B, third subpanel |

##### S2.4 Optimization and Observation-Ratio Training

QM9-Single and GEOM models were trained for 200 epochs using AdamW, a peak learning rate of $3 \times 10^{-4}$, weight decay of $10^{-2}$, gradient clipping at norm 1, and an exponential moving average (EMA) decay of 0.999. The warmup-cosine schedule starts at $10^{-5}$ and uses a 1% warmup fraction. Training uses mixed precision, rotational augmentation, and random seed 42. Batch sizes are 512 for GEOM-QM9 and 32 for GEOM-Drugs.

Full models are trained and validated with complete projections. Mixed models independently sample each molecule's observation fraction from $\{0.3, 0.5, 0.8, 1.0\}$ with equal probability. Checkpoint selection minimizes the arithmetic mean validation loss across these fractions. Fixed-ratio specialists use their designated observation fraction for both training and validation.

##### S2.5 Peptide Adaptation and Checkpoints

Peptide Full and Mixed models were initialized from the corresponding GEOM-Drugs EMA checkpoints and adapted for 30 epochs. Adaptation uses a peak learning rate of $3 \times 10^{-5}$, an initial rate of $10^{-6}$, and 3% warmup. Each epoch samples 46,000 peptide examples and supplements them with GEOM-Drugs replay examples to obtain a 75:25 peptide/Drugs mixture. Atom-count buckets with upper limits $(128, 181, 256, 384, 500)$ use batch sizes $(32, 16, 8, 4, 2)$, with gradient accumulation normalized to 32 graphs. The curriculum allows up to 30 residues during epochs 1–3, 40 during epochs 4–6, and 50 thereafter. Flow and loss settings are retained from the small-molecule models.

We selected the checkpoint with the lowest validation loss among those whose GEOM-Drugs loss remained within 5% of or below its pre-transfer value. The selected EMA epochs are 109/198 for GEOM-QM9 Full/Mixed, 159/197 for GEOM-Drugs Full/Mixed, and 29/20 for PDB-Pep Full/Mixed. The peptide retention criterion prevents selection solely on peptide validation performance at the expense of the small-molecule task.

### S3 Evaluation Protocols

Table S2 distinguishes the atoms supplying an observation from those contributing to the three-dimensional score. In particular, the presence of explicit hydrogens in a projection can supply information about the orientation of a functional group even when only heavy atoms contribute to its RMSD.

**Table S2:** Atoms, correspondence, and transformations used to score a target.

| Dataset | Projectable atoms | RMSD atoms | Alignment and correspondence |
| --- | --- | --- | --- |
| QM9-Single | All, including H | All, including H | Fixed order. Reflection allowed except in the stereochemistry test |
| GEOM | All, including H | Heavy atoms | Proper rotation, symmetry matching |
| PDB-Pep | Heavy atoms with caps | Experimental heavy atoms | Proper rotation, fixed atom order |
| Illustrations | Visible heavy atoms | Heavy atoms | Proper rotation, matching symmetry-equivalent atoms in the graph |

All alignments include translation. The separate QM9-Single stereochemistry test scores heavy atoms using proper rotations only. Atoms with masked positions still contribute to RMSD if included in the scoring set.

#### S3.1 Target RMSD and Candidate Selection

For generated coordinates $X$, reference coordinates $Y$, scoring atoms $A$, and allowed atom mappings $\mathcal{P}$, we use eq (S4) for the three-dimensional root-mean-square deviation (RMSD),

$$d(X,Y) = \min_{\pi \in \mathcal{P}, Q, a} \left[ \frac{1}{|A|} \sum_{i \in A} \| X_{\pi(i)} Q + a - Y_i \|^2 \right]^{1/2}. \tag{S4}$$

Here $\pi$ maps atoms, $Q$ is the least-squares proper rotation (an orthogonal transformation for the QM9-Single design comparison),[26] and $a$ is a translation.

For $K$ ordered candidates, first-sample RMSD is defined as $d(X_1, Y)$, whereas oracle best-of-$K$ RMSD is the smallest RMSD among scorable candidates. The eligible oracle restricts this minimum to candidates satisfying all output criteria: for G+S+R, this offline comparison refines every post-Solver eligible candidate and records the minimum RMSD among those passing final validation, whereas routine inference refines only the single candidate chosen after S. Failed requests carry no numerical RMSD and are counted as unrecovered at all thresholds.

#### S3.2 Projection Agreement

Projection error is measured in the conditioning frame, without realignment or recentering. For observed atoms $\mathcal{O}$, eq (S5) defines the component projection RMSE,

$$e(X) = \left[ \frac{1}{2|\mathcal{O}|} \sum_{i \in \mathcal{O}} \| \Pi(X_i) - P_i \|^2 \right]^{1/2}. \tag{S5}$$

Here, $\Pi$ denotes orthographic projection onto the input $xy$ plane, and $P_i$ is the observed planar position of atom $i$. The corresponding vector RMSE uses $|\mathcal{O}|$ in the denominator and is therefore $\sqrt{2}\,e(X)$. All projection-error summaries and the tolerance used in the energy-ranking control are expressed in component units.

GEOM projection errors include observed explicit hydrogens. PDB-Pep errors use observed modeled heavy atoms, including visible cap atoms, whereas image-case errors use the annotated heavy atoms. These observation sets differ from the 3D scoring sets. Projection error is undefined when no atom is observed. An aligned 3D error measures target recovery, while a fixed-frame projection error measures consistency with the supplied observations.

#### S3.3 Ensemble Matching and Target-Query Comparisons

**Conformer ensembles.** Graph-only ensemble methods request $2n_{\mathrm{ref}}$ candidates from molecular connectivity. MolLift generates two candidates for each reference-specific projection and pools the resulting $2n_{\mathrm{ref}}$ structures.

For $n_{\mathrm{ref}}$ reference conformers and $L$ predictions, let $d_r = \min_{1 \le l \le L} d(X_l, Y_r)$. Recall matching error (MAT-R) and coverage (COV-R) follow eq (S6),

$$\mathrm{MAT{-}R} = \frac{1}{n_{\mathrm{ref}}} \sum_r d_r, \qquad \mathrm{COV{-}R} = \frac{1}{n_{\mathrm{ref}}} \sum_r \mathbf{1}[d_r < \delta]. \tag{S6}$$

Here, $\mathbf{1}$ denotes the indicator function. Precision metrics exchange the roles of reference and generated conformers. Molecules contribute equally to the reported means. Coverage thresholds $\delta$ are 0.5 Å for GEOM-QM9 and 0.75 Å for GEOM-Drugs. Failed molecules receive zero coverage in the fixed 998-molecule denominator. Matching errors are averaged over successfully scored molecules.

**Target recovery at a given threshold.** In main Figure 2a, each graph-only baseline scores the same first conformer against every reference of a molecule, whereas MolLift conditions on each reference’s own projection; recovery fractions are computed over all 12,885 GEOM-QM9 and 103,966 GEOM-Drugs queries.

**Accuracy with repeated sampling.** For main Figure 2b, we evaluated nested prefixes of the first $K$ candidates from the same ordered sequence and recorded the minimum RMSD per query, reporting means and medians over the 12,850 scorable GEOM-QM9 and 102,981 scorable GEOM-Drugs queries.

**End-to-end comparisons.** For main Figures 2c and 3c, each GEOM molecule or peptide fragment contributes a single target, and every method receives ten attempts on identical projections. Return counts span all requests, whereas paired mean differences are computed over targets returned by both methods, so pair counts vary across comparisons.

#### S3.4 Independent Checks on Final Coordinates

**Stereochemistry.** For each final structure, tetrahedral chiral tags were reassigned directly from three-dimensional coordinates in RDKit, compared against the input graph tags, and independently cross-checked via the sign of the normalized scalar triple product defined in Section S6. Any center exhibiting a bond vector of length $\le 10^{-9}$ Å, volume magnitude below 0.03, missing assignment, or disagreement between the two checks was classified as indeterminate. For each specified double bond, the cosine between the two stereo-defining substituent projections must be positive for same-side and negative for opposite-side assignments; while candidate selection requires only the specified sign, stereochemical accuracy reporting additionally classifies undefined directions and absolute cosines below $10^{-9}$ as indeterminate. A candidate passes only when every specified stereochemical element is verified, and molecules lacking a given element type are excluded from that type’s denominator.

**Local geometry.** Core geometric checks (PB-core) were executed with PoseBusters 0.6.5 (`mol` configuration)[27] under NumPy 2.2.6 and OpenBLAS, covering molecular loading, sanitization, InChI conversion, connectedness, absence of radicals, bond lengths, angles (via 1,3 distances), intramolecular heavy-atom clashes, aromatic and nonaromatic ring geometry, and double-bond flatness while omitting energy and protein–ligand checks. Amide planarity was assessed separately using a maximum absolute heavy-atom deviation of 0.25 Å from the best-fit plane, and individual structures may fail multiple checks simultaneously. As a joint metric of global accuracy and chemical validity, we report the fraction of all requests yielding outputs that both pass PB-core and lie within target RMSD $\leq 1$ Å on GEOM or $\leq 2$ Å on peptides and literature illustrations.

**Peptide backbone.** Backbone dihedral angles $\omega$, $\phi$, and $\psi$ were computed over experimental atom indices (excluding synthetic caps), classifying peptide bonds as cis ($|\omega| < 30^\circ$), trans ($|\omega| > 150^\circ$), or twisted (intermediate values). Ramachandran scores for $\phi, \psi$ pairs were obtained via periodic bilinear interpolation over the six Top8000 grids[28] (rotarama_data, revision 76aae74), evaluated in priority order across Gly, Pro (selecting the cis grid when the preceding $|\omega| < 90^\circ$ and trans otherwise), pre-Pro, Ile/Val, and general categories. Scores $\geq 0.02$ were classified as favored, with lower bounds for allowed conformations set to 0.0005 (general), 0.002 (cis-Pro), and 0.001 (all other categories); lower scores were counted as outliers, and residues without an applicable reference grid were excluded from the denominator.

#### S3.5 Uncertainty and Paired Comparisons

Each eligible query receives equal weight within an analysis. To account for within-unit dependence, bootstrap resampling was performed over whole molecules on GEOM, source chains on PDB-Pep, and cases or source publications for literature illustrations, drawing all paired observations within each sampled unit jointly across both arms. Percentile 95% confidence intervals (CIs) are reported for means and paired differences using 10,000 replicates in main-figure analyses (increased to 100,000 for cohorts of at most 19 independent units), with repeated annotations averaged within each case prior to resampling.

Two-sided paired permutation tests exchanged method labels jointly across all observations within each independent unit, enumerating all permutations for up to 19 units and drawing 19,999 random exchanges (plus the observed assignment) otherwise. Holm adjustment was applied within families of related comparisons: overall and length-stratified adaptation analyses form distinct families, Table S7 specifies the families for initialization and fixed-coordinate contrasts, and single-pair differences are reported descriptively (with full family assignments recorded in the companion data). All intervals capture sampling variability across targets at fixed model weights, are pointwise, and exclude training-seed variability.

### S4 Ensemble and Target Recovery on GEOM

#### S4.1 Ensemble Precision and Local Geometry

Table S3 complements the recall and matching results in main Table 1 by reporting precision coverage—the fraction of generated structures lying close to at least one reference conformer (Figure S1)—alongside local geometric validity, which captures a distinct aspect of quality (for instance, ETKDGv3 achieved the highest PB-core pass fraction on GEOM-Drugs despite covering fewer reference conformers than the learned models).

**Table S3:** Ensemble precision and PB-core pass fractions before S or R.

| Method | COV-P | Analyzed | Passed | Conditional | Effective |
|---|---|---|---|---|---|
| *GEOM-QM9* | | | | | |
| ETKDGv3 | 0.8473 | 1900 | 1734 | 0.9126 | 0.8687 |
| Torsional Diffusion | 0.8635 | 1904 | 1725 | 0.9060 | 0.8642 |
| DiTMC | **0.9321** | 1992 | 1812 | 0.9096 | 0.9078 |
| ET-Flow | 0.9064 | 1992 | 1815 | 0.9111 | 0.9093 |
| MCF | 0.9099 | 1992 | 1806 | 0.9066 | 0.9048 |
| MolLift Full (no projection) | 0.0013 | — | — | — | — |
| MolLift Mixed (no projection) | **0.8067** | — | — | — | — |
| MolLift Full | 0.9572 | 1978 | 1807 | 0.9135 | 0.9053 |
| MolLift Mixed | **0.9596** | 1978 | 1805 | 0.9125 | 0.9043 |
| *GEOM-Drugs* | | | | | |
| ETKDGv3 | 0.3603 | 1994 | 1981 | 0.9935 | 0.9925 |
| Torsional Diffusion | 0.5083 | 1994 | 1707 | 0.8561 | 0.8552 |
| DiTMC | **0.6903** | 1996 | 1884 | 0.9439 | 0.9439 |
| ET-Flow | 0.6790 | 1996 | 1882 | 0.9429 | 0.9429 |
| MCF | 0.6207 | 1996 | 1847 | 0.9254 | 0.9254 |
| MolLift Full (no projection) | 0.0000 | — | — | — | — |
| MolLift Mixed (no projection) | **0.3729** | — | — | — | — |
| MolLift Full | **0.7990** | 1982 | 1878 | 0.9475 | 0.9409 |
| MolLift Mixed | 0.7976 | 1982 | 1876 | 0.9465 | 0.9399 |

COV-P uses all 998 molecules per dataset. Bold indicates the highest COV-P within each input setting. We tested two candidate slots per molecule with a 120 s limit per molecule. Conditional and effective fractions divide PB-core passes by the analyzed structures and by all 1,996 slots, respectively. Dashes indicate settings without this check. Full and Mixed received complete projections unless indicated otherwise.

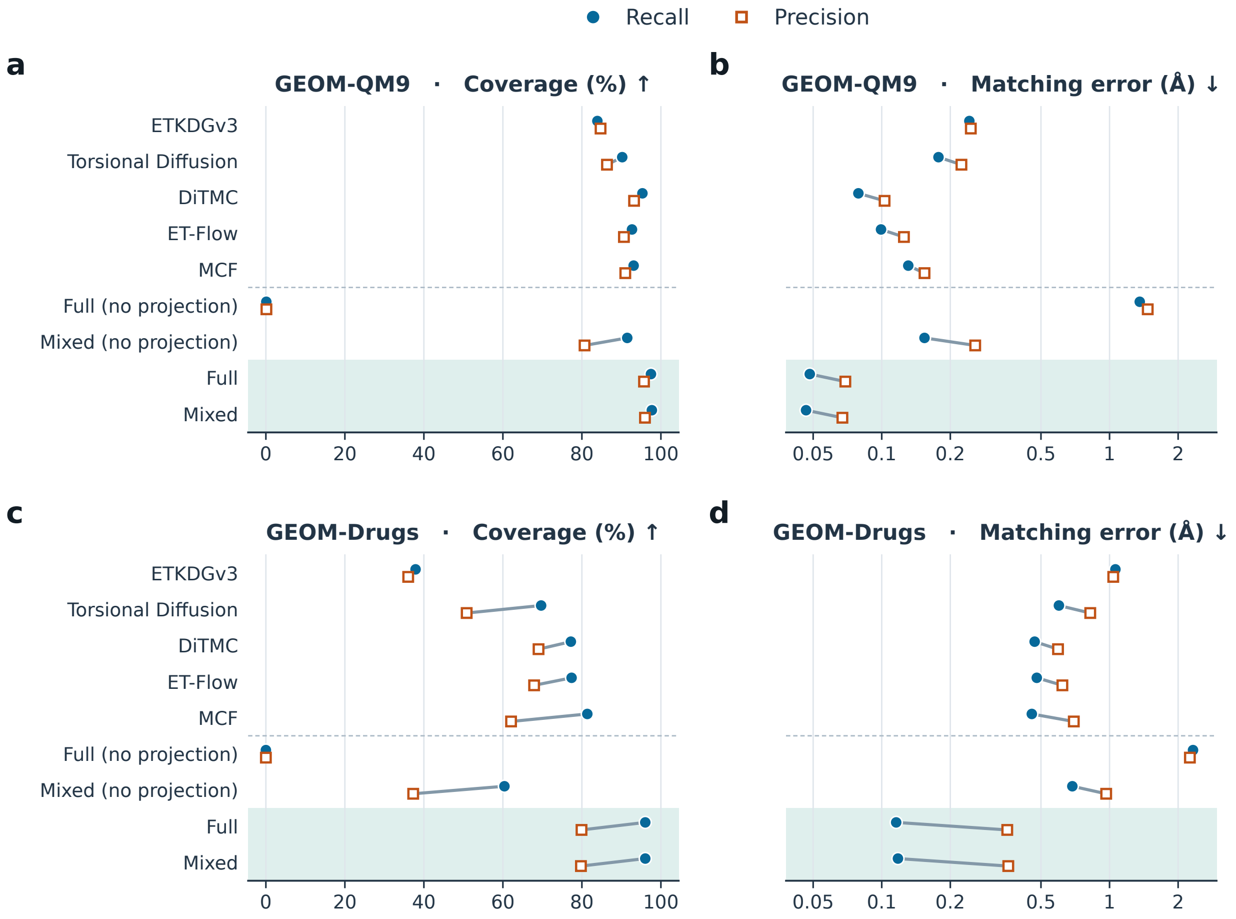


**Figure S1:** Coverage and matching error on GEOM. **(a,b)** Recall and precision coverage and matching error on GEOM-QM9. **(c,d)** Corresponding GEOM-Drugs results. Filled circles denote recall and open squares precision. Shaded rows receive target-derived projections. Other rows do not. Full and Mixed use complete projections. Full (no projection) and Mixed (no projection) have projection features withheld at inference. Coverage uses all 998 molecules per dataset and thresholds of 0.5 Å for QM9 and 0.75 Å for Drugs. Matching error uses successfully scored molecules. Evaluation protocols are defined in Section S3.

#### S4.2 Target Recovery with Repeated Sampling

To evaluate how repeated sampling improves proximity to the target, Full was used under complete projections to draw ten independent candidates per query, recording the minimum RMSD among the first 1, 2, 5, and 10 candidates for each scorable target (Table S4). Mean RMSD declined markedly with increasing sample budget on both datasets, dropping more steeply than the median owing to targets with large first-sample errors.

**Table S4:** Nested oracle RMSD for Full with complete projections (Å).

| Dataset | $K$ | Scored/requested | Mean | 95% CI | Median |
| --- | --- | --- | --- | --- | --- |
| GEOM-QM9 | 1 | 12850/12885 | 0.1881 | [0.1362, 0.2499] | 0.0297 |
| | 2 | | 0.1285 | [0.0896, 0.1784] | 0.0251 |
| | 5 | | 0.0754 | [0.0470, 0.1154] | 0.0222 |
| | 10 | | 0.0644 | [0.0387, 0.0997] | 0.0213 |
| GEOM-Drugs | 1 | 102981/103966 | 0.9172 | [0.8814, 0.9502] | 0.0693 |
| | 2 | | 0.4909 | [0.4710, 0.5095] | 0.0210 |
| | 5 | | 0.1038 | [0.0983, 0.1092] | 0.0169 |
| | 10 | | 0.0340 | [0.0316, 0.0366] | 0.0159 |

##### S4.3 Training with Entire Projections Withheld

To disentangle the absence of target information from exposure to an unseen observation mask, we repeated GEOM-QM9 Mixed training while withholding the entire projection with 10% probability (assigning probability 0.225 to each of the four nonzero fractions). On dropped examples, the zero mask suppressed all atom-level and pairwise projection features as well as the projection loss, leaving graph features and coordinate and bond losses active. Architecture, training budget, random seed (42), and validation-based checkpoint selection across the four nonzero fractions remained unchanged, yielding an EMA checkpoint at epoch 192 versus epoch 198 for the original Mixed model.

Table S5 contrasts the two training regimes. With the retrained weights held fixed, supplying a complete projection rather than an empty mask—both of which were encountered during training—lowered mean first-sample RMSD by 0.3890 Å (paired 95% CI 0.3615–0.4164) and oracle best-of-10 RMSD by 0.1306 Å (0.1160–0.1452).

**Table S5:** Whole-projection dropout during GEOM-QM9 Mixed training.

| Metric | Obs. (%) | Pairs | Original | Dropout | Difference | 95% CI |
| --- | --- | --- | --- | --- | --- | --- |
| COV-R | 0 | 998 | 91.48 | 92.68 | 1.20 | [0.31, 2.13] |
| COV-P | 0 | 998 | 80.67 | 81.79 | 1.11 | [0.31, 1.91] |
| MAT-R | 0 | 988 | 0.1541 | 0.1410 | −0.0130 | [−0.0190, −0.0071] |
| MAT-P | 0 | 988 | 0.2572 | 0.2379 | −0.0193 | [−0.0255, −0.0130] |
| First | 0 | 989 | 0.5078 | 0.4920 | −0.0159 | [−0.0315, −0.0005] |
| First | 30 | 989 | 0.2481 | 0.2485 | 0.0003 | [−0.0112, 0.0116] |
| First | 50 | 989 | 0.1524 | 0.1537 | 0.0013 | [−0.0072, 0.0098] |
| First | 80 | 989 | 0.1145 | 0.1160 | 0.0016 | [−0.0064, 0.0099] |
| First | 100 | 989 | 0.1030 | 0.1030 | 0.0000 | [−0.0057, 0.0057] |
| Oracle | 0 | 989 | 0.1740 | 0.1747 | 0.0007 | [−0.0066, 0.0081] |
| Oracle | 30 | 989 | 0.0764 | 0.0738 | −0.0026 | [−0.0063, 0.0010] |
| Oracle | 50 | 989 | 0.0559 | 0.0555 | −0.0004 | [−0.0025, 0.0019] |
| Oracle | 80 | 989 | 0.0496 | 0.0485 | −0.0011 | [−0.0041, 0.0021] |
| Oracle | 100 | 989 | 0.0461 | 0.0441 | −0.0020 | [−0.0048, 0.0011] |

Coverage values are percentages and their differences are percentage points. MAT and target RMSDs are in Å. Difference is dropout minus original, paired by molecule. First and Oracle are the first sample and best of ten. Both models generated conformers for the same 996 molecules. Coverage includes all 998 molecules, with zero coverage for failures. MAT uses the same 988 scorable molecules for both models. Target recovery uses a separate set of 989 targets. The original weights were retained for all other experiments.

### S5 Generator Design on QM9-Single

#### S5.1 Coordinate Representation

We compared absolute position embedding (APE), relative position embedding (RPE), and an SO(3) variant across the 13,083 QM9-Single test molecules under the all-atom scoring protocol in Table S2. Because APE and RPE achieved closely comparable accuracy under complete projections (Table S6 and main Figure 4b), APE was adopted for all subsequent experiments. APE and RPE were trained with batch size 512, whereas SO(3) employed four GPUs with 32 molecules per GPU; note that first-sample means in Table S6 and main Figure 4a derive from independent sampling runs and may therefore differ slightly.

**Table S6:** Architecture and matched training/test observation-ratio ablations.

| Setting | First mean | First median | Oracle mean | Oracle median |
| --- | --- | --- | --- | --- |
| APE, ratio 1.0 | 0.0275 | 0.0082 | 0.0105 | 0.0071 |
| RPE, ratio 1.0 | 0.0295 | 0.0080 | 0.0108 | 0.0069 |
| SO(3), ratio 1.0 | 0.4660 | 0.3365 | 0.0909 | 0.0651 |
| APE, ratio 0.0 | 0.8833 | 0.8826 | 0.4621 | 0.5627 |
| APE, ratio 0.3 | 0.5463 | 0.6037 | 0.1727 | 0.0351 |
| APE, ratio 0.5 | 0.3213 | 0.0682 | 0.0623 | 0.0191 |
| APE, ratio 0.8 | 0.0929 | 0.0158 | 0.0198 | 0.0125 |

Errors are in Å. First and Oracle use the first sample and the closest of ten, respectively. SO(3) uses a different four-GPU batch configuration.

#### S5.2 Training across Observation Fractions

When some atoms were hidden, Mixed approached the performance of models trained at a fixed observation fraction (main Figure 4a). The model trained only at the test fraction did not always give the lowest oracle RMSD.

#### S5.3 Sensitivity to Stereochemical Labels

Because a global depth reflection ($z \mapsto -z$) leaves the planar projection invariant, the Generator's built-in parity check can invert $z$ when all evaluated centers are reversed; however, it inspects only centers with four explicit neighbors and cannot resolve mixtures of correct and inverted centers, motivating an evaluation of local stereochemical supervision during training.

We conducted a controlled intervention on the 13,083 QM9-Single test molecules under complete projections, deriving discrete tetrahedral labels from reference conformations because QM9-Single SMILES lack explicit chiral tags. Three models were compared at validation-selected epoch 150 checkpoints (training seed 42): the baseline Generator, a variant augmented with directional stereochemical input features, and the same variant further trained with a unit-weight per-center signed-volume penalty (sharing initialization and training budget with the second run). Both generation and filtering received the projection and designated input tags, and heavy-atom accuracy was scored using proper rotations only.

Across 9,465 targets bearing specified centers, the first candidate preserved all configurations in 4,726, 4,739, and 4,714 cases for the three models, respectively; adding the signed-volume penalty to the directional input altered the pass rate by $-0.26$ percentage points (95% CI $-0.64$ to 0.12, exact paired McNemar $p = 0.190$). Moreover, inverting all input chiral tags under fixed sampling noise altered agreement with the original tags at one or more centers in only 6 of 3,630 paired candidates from the third model. This weak responsiveness motivated enforcing stereochemistry at the coordinate optimization stage rather than relying on generator supervision, and the experimental weights were not carried forward to the main benchmarks.

### S6 Candidate Processing and End-to-End Reconstruction

#### S6.1 Processing Cohorts

The end-to-end study uses one target per molecule and ten attempts per query. Fixed cohorts comprise 989 GEOM-QM9 molecules, 989 GEOM-Drugs molecules, and 1,000 peptide fragments. From the supported 998-molecule GEOM sets, QM9 excludes seven reference-mapping and two parsing failures, while Drugs excludes seven mapping failures and two targets without complete candidate sets. Peptides were selected as described in Section S2.

Full and Mixed are evaluated at observation fractions of 0.6, 0.8, and 1.0, with paired masks. We compare G, G+S, G+R, and G+S+R. GEOM processing retains explicit hydrogens. PDB-Pep uses the heavy-atom input representation with hydrogens added internally for force-field calculations. The same Solver definition is used throughout.

#### S6.2 Geometric Objective and Restraints

The Solver (S) optimizes each candidate against the observed projection and restraints derived from its molecular graph. Let $\mathcal{O}$ denote observed atoms, $\mathcal{B}$ bonded pairs, $\mathcal{A}$ angle triplets, and $\mathcal{T}$ parameterized torsions. Equation (S7) gives the first four terms.

$$
\begin{aligned}
L_{\text{proj}} &= \frac{1}{2|\mathcal{O}|} \sum_{i \in \mathcal{O}} \|\Pi(X_i) - P_i\|^2, \\
L_{\text{bond}} &= \frac{1}{|\mathcal{B}|} \sum_{ij \in \mathcal{B}} (\|X_i - X_j\| - b_{ij})^2, \\
L_{\text{angle}} &= \frac{1}{|\mathcal{A}|} \sum_{ijk \in \mathcal{A}} (\theta_{ijk} - a_{ijk})^2, \\
L_{\text{torsion}} &= \frac{1}{|\mathcal{T}|} \sum_{\tau \in \mathcal{T}} \frac{1}{2} [V_{1,\tau}(1 + \cos \phi_\tau) + V_{2,\tau}(1 - \cos 2\phi_\tau) + V_{3,\tau}(1 + \cos 3\phi_\tau)].
\end{aligned}
\tag{S7}
$$

Here, $X_i$ is the candidate coordinate of atom $i$, $P_i$ its observed planar coordinate, and $\Pi$ the projection onto the observation plane. The parameters $b_{ij}$ and $a_{ijk}$ are reference bond lengths and angles, while $V_{1,\tau}$, $V_{2,\tau}$, and $V_{3,\tau}$ are MMFF torsion coefficients.[29] Angles are measured in radians. For a quadruple $(i, j, k, l)$, define $b_0 = X_i - X_j$, $b_1 = X_k - X_j$, and $b_2 = X_l - X_k$. With $\widehat{b}_1 = b_1/\|b_1\|$, removing the components of $b_0$ and $b_2$ along $\widehat{b}_1$ gives $v$ and $w$, and the dihedral is $\phi = \operatorname{atan2}[(\widehat{b}_1 \times v) \cdot w, v \cdot w]$. This convention is consistent with the imported MMFF torsion coefficients.

For each specified tetrahedral center $c$, explicit neighbors are ordered by atom index, and the normalized scalar triple product $q_c$ is computed as the determinant of the three unit vectors directed from $c$ to its first three ordered neighbors. Its expected sign $s_c$ is obtained by assigning $-1$ to the RDKit clockwise tag and $+1$ to the counterclockwise tag, multiplied by the permutation parity mapping the original neighbor order to the sorted order (incorporating all four explicit neighbors when present, or placing a single implicit hydrogen in the fourth position when only three explicit neighbors exist). Computing signs directly from graph topology avoids reliance on an auxiliary whole-molecule 3D embedding.

For a nonbonded pair $ij$, let $h_{ij} = [d_{ij}^{\min} - \|X_i - X_j\|]_+^2$, where $[x]_+ = \max(x, 0)$ and $d_{ij}^{\min}$ is a soft lower bound. Equation (S8) combines local and worst-case penalties with a separate measure of planarity.

$$
\begin{aligned}
L_{\text{chiral}} &= \text{mean}_c [0.08 - s_c q_c]_+^2 + \max_c [0.08 - s_c q_c]_+^2, \\
L_{\text{clash}} &= \text{mean}_{ij}\, h_{ij} + \max_{ij} h_{ij}, \\
L_{\text{planar}} &= \sum_{g \in \mathcal{H}} \lambda_{\min} \left( \frac{1}{|g|} \sum_{i \in g} (X_i - \bar{X}_g)(X_i - \bar{X}_g)^{\mathsf{T}} \right),
\end{aligned}
\tag{S8}
$$

Here $\mathcal{H}$ contains the planar groups, $\bar{X}_g$ is the centroid of group $g$, and $\lambda_{\min}$ is the smallest covariance eigenvalue. Empty constraint sets contribute zero.

Because a single neighbor triplet can retain the expected handedness even when a fourth substituent lies on the wrong side of the center, every explicit neighbor triplet is restrained. For triplet $f$, let $V_f$ and $Q_f$ denote the signed scalar triple products of its bond vectors and unit bond vectors, respectively, multiplied by the expected sign; in RDKit neighbor order, triplets $(123), (124), (134), (234)$ carry expected signs $(s, -s, s, -s)$ with $s = +1$ for counterclockwise and $s = -1$ for clockwise tags (reducing to $(123)$ alone when only three explicit neighbors are present). For each specified double bond $b$, the two defining substituent vectors are projected orthogonally to the bond axis, and $c_b$ denotes the cosine between these projections multiplied by $+1$ for same-side or $-1$ for opposite-side configurations.

Equation (S9) gives the additional penalties, with distances in Å and volumes in $Å^3$.

$$
\begin{aligned}
L_{\text{orient}} &= \sum_f \left( 20[0.12 - Q_f]_+^2 + 3[0.20 - V_f]_+^2 \right) \\
&\quad + \sum_b \left( 2(1 - c_b) + 6[0.90 - c_b]_+^2 \right), \\
L_{\text{dist}} &= 25 \sum_{ij \in \mathcal{B}} [|d_{ij} - b_{ij}| - 0.07]_+^2 \\
&\quad + 15 \sum_{ij \in \mathcal{D}} \left( [\ell_{ij} - d_{ij}]_+^2 + [d_{ij} - u_{ij}]_+^2 \right).
\end{aligned}
\tag{S9}
$$

Here $d_{ij}$ is the interatomic distance. We obtain lower and upper bounds from the RDKit molecular bounds matrix with van der Waals scaling enabled. For pairs two bonds apart, $\ell_{ij}$ and $u_{ij}$ are 0.89 times the lower bound and 1.11 times the upper bound. For heavy atoms more than two bonds apart, only a lower bound applies, scaled by 0.80. These pairs form $\mathcal{D}$, which is empty if the bounds matrix is unavailable.

Equation (S10) gives the full objective.

$$
\begin{aligned}
L &= 20L_{\text{proj}} + 10L_{\text{bond}} + 5L_{\text{angle}} + 0.15L_{\text{torsion}} \\
&\quad + 5L_{\text{chiral}} + 10L_{\text{planar}} + 2L_{\text{clash}} + L_{\text{orient}} + L_{\text{dist}}.
\end{aligned}
\tag{S10}
$$

The weights balance projection agreement and local geometry. We do not interpret $L$ as a molecular free energy.

Equilibrium bond lengths and angles are drawn hierarchically from RDKit MMFF94s parameters for the input graph, falling back to UFF parameters and then topology-based approximations, so that none of these restraints depend on target conformer coordinates.[29,30] Bond fallbacks sum covalent radii adjusted by 0, $-0.12$, $-0.22$, and $-0.08$ Å for single, double, triple, and aromatic bonds, substituting bond-type constants outside 0.8–2.5 Å; angle fallbacks follow hybridization and ring-size rules, while parameterized torsions use MMFF coefficients and unparameterized torsions are omitted.

Planar groups comprise five- and six-member aromatic rings and local aromatic or $sp^2$ neighborhoods containing at least four atoms. For double bonds with a specified E/Z configuration, the second sum in $L_{\text{orient}}$ in eq (S9) also restrains the relative orientation and coplanarity of the defining substituents. Nonbonded atom pairs separated by more than two graph edges have a soft lower distance bound of $0.62(r_i^{\mathrm{vdW}} + r_j^{\mathrm{vdW}})$, where $r_i^{\mathrm{vdW}}$ is the van der Waals radius of atom $i$. Small vector norms are clamped to maintain numerical stability.

#### S6.3 Optimization Schedule

Whereas MolLift candidates are generated directly in the observation frame, graph-only starts from ETKDGv3 and DiTMC are first rigidly oriented by singular value decomposition of the cross-product matrix between centered 3D and planar coordinates to obtain two orthonormal in-plane axes, with their cross product defining depth and a translation aligning the planar centroids. Solely for this orientation step, missing planar positions are initialized from an independent ETKDGv3 embedding (seeds 42–49, first success; relaxed up to 200 steps with MMFF94s or fallback UFF when parameters are available) or, if embedding fails, a 2D depiction aligned to the visible atoms; only measured positions enter $L_{\mathrm{proj}}$.

All finite starts are optimized jointly in a single batch using Adam (learning rate 0.035) for up to 600 steps, stepping the reprojection weight from 2 during the first 180 steps to 20 thereafter while holding all other weights fixed along each candidate’s single trajectory.

At every iteration, the full objective (reprojection weight 20) is evaluated and the lowest-objective coordinates are retained separately for each start. Early stopping triggers once at least 30 full-weight steps have elapsed, all starts have gone at least 30 consecutive full-weight steps without improvement, and the maximum relative objective change in the final step falls below $10^{-6}$, after which the retained coordinates undergo stereochemical screening.

#### S6.4 Force-Field Relaxation

The Refiner (R) preserves atom order, connectivity, bond orders, formal charges, and specified stereochemistry when constructing the RDKit/Open Babel representation.[31] Explicit input hydrogens are retained. For heavy-atom PDB-Pep and image inputs, hydrogens are added with coordinates for force-field calculations and omitted from the returned input-atom representation. No protonation-state or tautomer enumeration is performed.

Refinement begins with up to 50 steepest-descent steps to relax hydrogens while fixing heavy atoms, followed by up to five coordinate-update steps. Each proposed update may be backtracked at scales $1, 1/2, \ldots, 1/256$. Acceptance requires heavy-atom RMS displacement from the initial candidate no greater than 0.05 Å, maximum input-atom displacement no greater than 0.15 Å, component projection-RMSE increase no greater than 0.03 Å, and maximum soft-clash penetration increase no greater than $10^{-6}$ Å. Each previously correct specified stereochemical assignment must be preserved. The energy must not exceed the last accepted value by more than $10^{-8}$ in the force-field energy units. The convergence setting is $10^{-4}$.

If a proposed update is rejected across all step sizes, relaxation terminates at the last accepted state; if no update is accepted, the input coordinates proceed unchanged to final validation. Notably, these acceptance criteria bound deviations relative to the input structure rather than enforcing absolute bond-length or bond-angle validity thresholds.

#### S6.5 Reference-Free Output Selection

The G-only baseline returns candidate 1 without stereochemical screening, counting nonfinite coordinates as a failure. For G+S, eligibility requires finite coordinates, a finite Solver objective, and verified configurations at every specified tetrahedral center and double bond (with unresolved assignments disqualified); the workflow selects the eligible candidate with the lowest full-weight Solver objective, breaking ties by generation order. For G+S+R, only this selected conformer proceeds to R, and a valid return requires successful relaxation, finite coordinates, finite force-field energy and component projection RMSE, and preserved final stereochemistry, with energy acting solely as a numerical sanity check rather than a ranking criterion. Any failure at selection or refinement yields a nonreturn without trying a second candidate or resampling, and the identical selection and refinement protocol governs all alternative initializers paired with S+R.

**Comparisons without a Solver score.** In the Solver-free G+R control, all candidates undergo refinement, and eligible refined structures within component projection error $e(X) \leq e_{\min} + w$ ($w = 0.10$ Å, where $e_{\min}$ is the minimum eligible error) are retained; the workflow then selects the lowest-energy conformer within the highest-priority available force-field tier (MMFF94s, MMFF94, then UFF, never comparing energies across force fields), breaking ties by generation order.

To verify consistency with the offline oracle computation, each selected conformer was independently refined; across all 2,997 returned structures—spanning Full under complete projections on GEOM-QM9, GEOM-Drugs, and PDB-Pep alongside PDB-Pep Mixed on the 19 illustrations—the resulting coordinates matched the corresponding offline refinements identically.

#### S6.6 Matched Initializers and Fixed Planar Coordinates

DiTMC[1] and ETKDGv3[32,33] generated starting conformers for S from molecular connectivity using their standard protocols, paired with MolLift by molecular identity, atom order (including explicit hydrogens), target projection, and observed indices. DiTMC employed the APE-B checkpoints for GEOM-QM9 (step 250) and GEOM-Drugs (step 50); reusing 6,502 QM9 and 9,494 Drugs starts in sampling order from the ensemble evaluation, we drew the remaining 3,388 and 396 starts with the same checkpoints to complete ten attempts per molecule and shared these starts across both visibility levels.

In the independent fixed-$xy$ classical control, each ETKDGv3 conformer was least-squares aligned to the visible positions, its observed $x, y$ coordinates were replaced by the measured values, and the first atom’s depth was anchored at zero to remove global translation. All remaining depths and the full three-dimensional coordinates of hidden atoms were then minimized for up to 1,000 L-BFGS-B iterations using analytic MMFF94s gradients, selecting the lowest-energy converged, finite, stereochemically consistent conformer (breaking ties by index) independently of S and R.

For stereochemical verification, this fixed-$xy$ control required agreement with RDKit tetrahedral tags together with a normalized volume magnitude exceeding $10^{-4}$, taking the fourth explicit neighbor as the local origin when four explicit neighbors were present.

**Table S7:** Paired comparison of selected structures and oracle best-of-10 RMSDs (Å) on GEOM.

| Dataset | Obs. (%) | Control | Pairs | $\Delta$ | 95% CI | $p_{\text{adj}}$ | Oracle C / M |
| --- | --- | --- | --- | --- | --- | --- | --- |
| GEOM-QM9 | 100 | DiTMC | 989 | 0.0793 | [0.0634, 0.0957] | $< 0.001$ | 0.1078 / 0.0750 |
| | | ETKDGv3 | 961 | 0.0657 | [0.0489, 0.0833] | $< 0.001$ | 0.1069 / 0.0723 |
| | | Fixed $xy$ | 955 | 0.0167 | [0.0016, 0.0327] | 0.0966 | 0.0652 / 0.0699 |
| | 60 | DiTMC | 989 | 0.0752 | [0.0584, 0.0921] | $< 0.001$ | 0.1375 / 0.0918 |
| | | ETKDGv3 | 961 | 0.0710 | [0.0534, 0.0897] | $< 0.001$ | 0.1325 / 0.0888 |
| | | Fixed $xy$ | 957 | 0.0304 | [0.0147, 0.0470] | 0.0012 | 0.0931 / 0.0879 |
| GEOM-Drugs | 100 | DiTMC | 989 | 0.4366 | [0.3693, 0.5049] | $< 0.001$ | 0.5187 / 0.0980 |
| | | ETKDGv3 | 988 | 0.4901 | [0.4225, 0.5582] | $< 0.001$ | 0.5670 / 0.0980 |
| | | Fixed $xy$ | 983 | 0.4625 | [0.3931, 0.5332] | $< 0.001$ | 0.5471 / 0.0974 |
| | 60 | DiTMC | 989 | 0.3884 | [0.3197, 0.4565] | $< 0.001$ | 0.6270 / 0.1131 |
| | | ETKDGv3 | 988 | 0.4396 | [0.3704, 0.5092] | $< 0.001$ | 0.6704 / 0.1131 |
| | | Fixed $xy$ | 983 | 0.3484 | [0.2801, 0.4202] | $< 0.001$ | 0.5447 / 0.1123 |

$\Delta$ is the mean selected RMSD for the control (C) minus that for MolLift (M), using Full at 100% and Mixed at 60%. Positive values favor MolLift. DiTMC and ETKDGv3 use S+R. Their oracle comparison uses eligible refined candidates. For fixed $xy$, the diagnostic oracle for both methods uses all scorable candidates. The $p$ values refer to selected structures. For initializers, Holm adjustment groups tests by dataset and endpoint. For fixed $xy$, each visibility level forms one family across both datasets and all three endpoints.

### S7 Peptide Adaptation and Initialization

#### S7.1 Recovery by Fragment Length

Fine-tuning the GEOM-Drugs checkpoints on PDB-Pep yielded pronounced oracle RMSD reductions across every length stratum (Table S8), indicating that adaptation improved access to accurate conformations even in length bins where first-sample error increased. Grouping the 884 source chains into 799 connected components for bootstrap resampling preserved the direction of all four overall effects.

**Table S8:** Reduction in mean RMSD (Å) after peptide adaptation, with 95% CIs.

| Residues | $n$ | Model | First sample | Oracle best-of-10 |
| --- | --- | --- | --- | --- |
| All | 1000 | Full | 0.201 [0.072, 0.333] | 1.790 [1.693, 1.892] |
| | | Mixed | 1.319 [1.156, 1.481] | 3.069 [2.919, 3.223] |
| 5–10 | 212 | Full | 0.945 [0.644, 1.254] | 0.966 [0.835, 1.099] |
| | | Mixed | 0.973 [0.702, 1.247] | 1.447 [1.286, 1.612] |
| 11–20 | 212 | Full | 0.804 [0.523, 1.089] | 2.099 [1.891, 2.309] |
| | | Mixed | 0.788 [0.518, 1.063] | 2.401 [2.182, 2.626] |
| 21–30 | 212 | Full | −0.195 [−0.417, 0.032] | 2.242 [2.055, 2.431] |
| | | Mixed | 1.082 [0.797, 1.382] | 3.602 [3.355, 3.857] |
| 31–40 | 202 | Full | −0.466 [−0.694, −0.225] | 1.849 [1.645, 2.052] |
| | | Mixed | 1.725 [1.365, 2.106] | 3.857 [3.521, 4.197] |
| 41–50 | 162 | Full | −0.216 [−0.532, 0.155] | 1.796 [1.516, 2.125] |
| | | Mixed | 2.271 [1.760, 2.829] | 4.386 [3.925, 4.891] |

Positive values indicate higher accuracy after adaptation. All ten candidates are Generator outputs before post-processing by S or R. The intervals use source-chain resampling.

##### S7.2 Stereochemistry of the First Candidate

Tracking a fixed candidate through geometric optimization separates local stereochemical repair from substitution by a different conformer (Figure S2). At 60% atom visibility, S restored all specified configurations in 920 of the 922 first candidates initially displaying both correct and inverted centers, whereas in the Solver-free G+R control, R alone fully corrected none of those 922 structures.

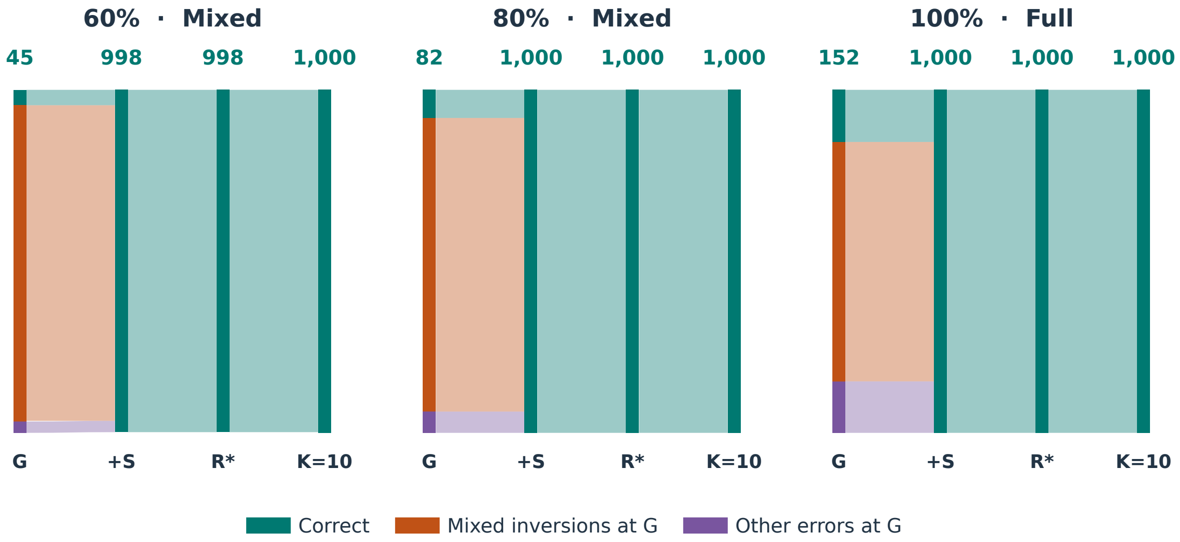



**Figure S2:** Tetrahedral configurations during peptide reconstruction. Each panel follows the first candidate for 1,000 peptides through S and an offline refinement (R*). The final column shows the output selected from ten candidates. Correct structures preserve all specified configurations. Mixed inversions at G indicate both correct and inverted centers in the same structure. Other errors at G cover the remaining assignments. Numbers give the count of fragments with all specified configurations correct at each stage. We used Mixed at 60% and 80% visibility and Full at 100%.

##### S7.3 The Effect of Initialization on Return Rates

Across the 1,000 test peptides, ETKDGv3 generated 2,223 valid starting conformers across 10,000 attempts (counting failed attempts against the ten-attempt budget, with no 120 s ensemble timeout applied). Exactly 312 peptides obtained at least one start, and all 312 yielded valid post-S+R outputs at every visibility level; only one exceeded 20 residues (Figure S3).

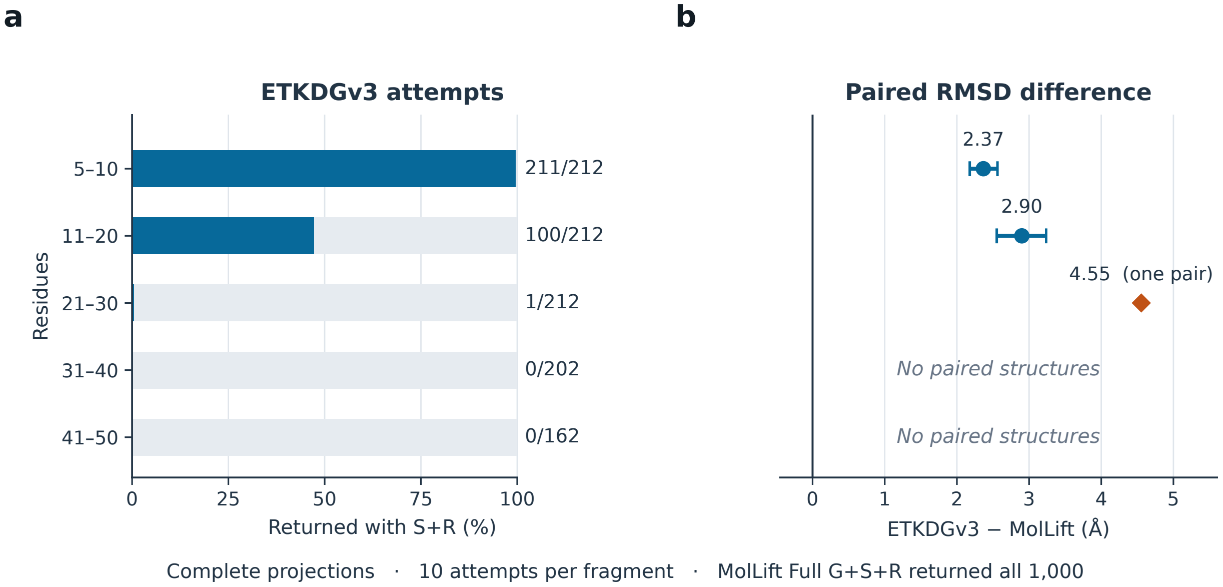


**Figure S3:** Availability of initial structures and accuracy after S+R with complete peptide projections. **(a)** Blue indicates an output and gray indicates no ETKDGv3 start. **(b)** The orange diamond marks a single peptide. Positive differences in mean RMSD (ETKDGv3 minus MolLift Full) favor MolLift. Error bars show source-chain bootstrap 95% CIs for groups with at least two source chains.

### S8 Accuracy, Stereochemistry, and Local Geometry

#### S8.1 Accuracy and Availability of Output

The processing branches summarized in Table S9 differ in both output availability and accuracy across returned structures—for example, Full G+R returned only a single peptide at 60% visibility. Across the 201 and 304 peptides returned by Mixed G+R at 60% and 80% visibility, mean RMSDs were 0.854 and 0.709 Å for G+R versus 0.824 and 0.686 Å for G+S+R, whereas across the 457 peptides returned by Full G+R under complete projections, the corresponding means were 0.432 and 0.496 Å.

**Table S9:** Number of returns and mean RMSD (Å) on returned structures, by observation fraction and processing branch.

| | | | G | | G+S | | G+R | | G+S+R | |
|---|---|---|---|---|---|---|---|---|---|---|
| Set | Model | Obs. (%) | $n$ | Mean | $n$ | Mean | $n$ | Mean | $n$ | Mean |
| QM9 | Full | 60 | 989 | 1.154 | 989 | 0.445 | 599 | 0.994 | 989 | 0.444 |
| | | 80 | 989 | 0.775 | 989 | 0.305 | 777 | 0.677 | 989 | 0.304 |
| | | 100 | 989 | 0.108 | 989 | 0.122 | 972 | 0.105 | 989 | 0.122 |
| | Mixed | 60 | 989 | 0.135 | 989 | 0.156 | 972 | 0.124 | 989 | 0.155 |
| | | 80 | 989 | 0.114 | 989 | 0.133 | 972 | 0.105 | 989 | 0.133 |
| | | 100 | 989 | 0.108 | 989 | 0.130 | 972 | 0.104 | 989 | 0.130 |
| Drugs | Full | 60 | 989 | 2.523 | 989 | 1.771 | 954 | 2.470 | 989 | 1.771 |
| | | 80 | 989 | 1.934 | 989 | 1.518 | 971 | 1.903 | 989 | 1.518 |
| | | 100 | 989 | 0.796 | 989 | 0.787 | 986 | 0.768 | 989 | 0.786 |
| | Mixed | 60 | 989 | 0.837 | 989 | 0.887 | 985 | 0.778 | 989 | 0.886 |
| | | 80 | 989 | 0.826 | 989 | 0.836 | 986 | 0.743 | 989 | 0.835 |
| | | 100 | 989 | 0.785 | 989 | 0.826 | 986 | 0.748 | 989 | 0.825 |
| PDB-Pep | Full | 60 | 1000 | 7.978 | 742 | 6.376 | 1 | 4.114 | 742 | 6.377 |
| | | 80 | 1000 | 6.878 | 897 | 6.427 | 13 | 2.709 | 897 | 6.428 |
| | | 100 | 1000 | 4.750 | 1000 | 3.018 | 457 | 0.432 | 1000 | 3.017 |
| | Mixed | 60 | 1000 | 4.834 | 1000 | 3.593 | 201 | 0.854 | 1000 | 3.593 |
| | | 80 | 1000 | 4.739 | 1000 | 3.265 | 304 | 0.709 | 1000 | 3.265 |
| | | 100 | 1000 | 4.771 | 1000 | 3.054 | 408 | 0.573 | 1000 | 3.054 |

Each row starts with the same ten candidates per target for 989 GEOM molecules or 1,000 PDB-Pep fragments. G reports the first candidate. G+S and G+S+R use the same selected candidate. A mean describes that workflow's returned structures.

#### S8.2 Independent Stereochemical Checks

Table S10 evaluates whole-molecule stereochemical fidelity, under which a single inverted or indeterminate center causes failure. On GEOM-Drugs under complete projections, 108 targets additionally specified 114 double-bond configurations: 1,050 of their 1,080 initial candidates preserved every specified configuration, and all 108 returned outputs retained all 114 specified double-bond configurations, while all 117 GEOM-Drugs outputs subject to the separate double-bond flatness check passed. Neither PDB-Pep nor the literature peptide cohort contained specified $E/Z$ assignments.

**Table S10:** Structures preserving all specified tetrahedral configurations.

| Dataset | Visible | G candidates | After S | G+S+R outputs |
|---|---|---|---|---|
| GEOM-QM9 | 100% | 7148/7460 | 7454/7460 | 746/746 |
| GEOM-Drugs | 100% | 384/400 | 400/400 | 40/40 |
| PDB-Pep | 60% | 450/10000 | 9995/10000 | 1000/1000 |
| | 80% | 787/10000 | 9994/10000 | 1000/1000 |
| | 100% | 1461/10000 | 9997/10000 | 1000/1000 |
| Illustrations | Manual | 7/190 | 190/190 | 19/19 |

Counts include only targets with a specified tetrahedral center. The first two result columns assess all ten candidates per target. The last assesses the structures actually returned. We used Full for complete inputs, Mixed for partial inputs, and PDB-Pep Mixed for the illustrations.

#### S8.3 Effect of Force-Field Refinement on Local Geometry

The same PB-core validation suite was applied to all ten raw candidates per target as well as to the selected conformer before and after R (Table S11). Raw candidates passed PB-core in 9,022/9,890 instances on GEOM-QM9, 9,254/9,890 on GEOM-Drugs, 3,525/10,000 on PDB-Pep, and 0/190 on the literature illustrations; for reference, 992 of the 1,000 experimental peptide structures and all 19 illustration references passed.

**Table S11:** Local geometry of the same selected structures before and after refinement.

| Dataset | Stage | PB-core | Bonds | Angles | Clash-free | Amide | Twisted | Outliers |
|---|---|---|---|---|---|---|---|---|
| GEOM-QM9 | Before R | 910/989 | 989/989 | 989/989 | 988/988 | 102/108 | — | — |
| | After R | 910/989 | 989/989 | 989/989 | 988/988 | 101/108 | — | — |
| GEOM-Drugs | Before R | 987/989 | 989/989 | 989/989 | 989/989 | 590/598 | — | — |
| | After R | 987/989 | 989/989 | 989/989 | 989/989 | 589/598 | — | — |
| PDB-Pep | Before R | 1000/1000 | 1000/1000 | 1000/1000 | 1000/1000 | 497/1000 | 4266/23733 | 4445/22722 |
| | After R | 1000/1000 | 1000/1000 | 1000/1000 | 1000/1000 | 487/1000 | 4105/23733 | 4112/22722 |
| Illustrations | Before R | 19/19 | 19/19 | 19/19 | 19/19 | 5/19 | — | — |
| | After R | 19/19 | 19/19 | 19/19 | 19/19 | 5/19 | — | — |

PB-core through Amide report passes among applicable structures. Bonds and Angles assess bond lengths and 1,3 distances. Amide planarity is separate from PB-core. Twisted and Outliers report twisted peptide bonds and Ramachandran outliers among evaluable bonds and angle pairs, respectively. Lower fractions are better in these two columns. Dashes indicate that these measures were evaluated only for PDB-Pep. We used Full with complete projections for GEOM and PDB-Pep and PDB-Pep Mixed for the illustrations.

On PDB-Pep, force-field refinement reduced both backbone error counts, though experimental references still exhibited far fewer anomalies (10 twisted peptide bonds out of 23,733 and 29 Ramachandran outliers out of 22,722 angle pairs).

### S9 Candidate Selection and Reliability

#### S9.1 First, Selected, and Closest Candidates

Table S12 contrasts reference-free selected outputs with the offline closest eligible candidates across nested budgets $K$, optimizing the first $K$ ordered candidates in a dedicated batch at each budget; at $K = 1$ the selected and closest structures coincide, and every target returned a valid structure across all budgets.

**Table S12:** Mean RMSD (Å) and returns as the number of candidates increases.

| Dataset | Fixed $n$ | $K$ | Returned | Selected | Oracle | Gap | 95% CI |
|---|---|---|---|---|---|---|---|
| GEOM-QM9 | 989 | 1 | 989/989 | 0.132 | 0.132 | 0.000 | — |
| | | 2 | 989/989 | 0.124 | 0.098 | 0.026 | [0.018, 0.035] |
| | | 5 | 989/989 | 0.131 | 0.082 | 0.049 | [0.038, 0.061] |
| | | 10 | 989/989 | 0.122 | 0.075 | 0.047 | [0.037, 0.059] |
| GEOM-Drugs | 989 | 1 | 989/989 | 0.830 | 0.830 | 0.000 | — |
| | | 2 | 989/989 | 0.814 | 0.472 | 0.342 | [0.299, 0.387] |
| | | 5 | 989/989 | 0.813 | 0.150 | 0.664 | [0.610, 0.718] |
| | | 10 | 989/989 | 0.786 | 0.098 | 0.688 | [0.635, 0.743] |
| PDB-Pep | 1000 | 1 | 1000/1000 | 4.769 | 4.769 | 0.000 | — |
| | | 2 | 1000/1000 | 4.138 | 3.886 | 0.252 | [0.210, 0.297] |
| | | 5 | 1000/1000 | 3.452 | 2.937 | 0.515 | [0.450, 0.583] |
| | | 10 | 1000/1000 | 3.017 | 2.454 | 0.563 | [0.497, 0.633] |
| Illustrations | 19 | 1 | 19/19 | 3.026 | 3.026 | 0.000 | — |
| | | 2 | 19/19 | 2.768 | 2.535 | 0.233 | [0.072, 0.437] |
| | | 5 | 19/19 | 2.589 | 2.328 | 0.261 | [0.048, 0.524] |
| | | 10 | 19/19 | 2.538 | 2.002 | 0.536 | [0.213, 0.916] |

Fixed $n$ counts targets with an output at all four budgets. RMSDs use these targets. Gap is selected minus offline eligible oracle, computed before rounding. The CI is for the paired gap. Returns count all requests. Models use Full with complete projections or PDB-Pep Mixed for illustrations.

Expanding the budget from $K = 1$ to $K = 10$ reduced mean selected RMSD on PDB-Pep from 4.769 to 3.017 Å; for 9GLX specifically, RMSD dropped from 5.822 Å with a single candidate to 3.603 Å (selected) versus 2.609 Å (offline eligible oracle) at $K = 10$.

#### S9.2 Indicators Available without a Reference

Candidate-set dispersion was defined as the median pairwise heavy-atom RMSD among all eligible post-Solver conformers (requiring at least two eligible structures), evaluated alongside the component projection RMSE of the returned structure. For each dataset and model, 30 independent validation targets were assessed at both 60% and 100% visibility; taking each target's median across available views, tertiles across targets established the three risk strata in main Figure 4d, which were held fixed across test visibilities (with missing indicators left unassigned).

### S10 Sensitivity to Projection Errors

Perturbation sensitivity was evaluated using the Mixed model under complete projections with ten candidates per target across 1,000 targets per dataset (the 989 benchmark targets plus 11 held-out molecules for each GEOM dataset, and the 1,000 screened PDB-Pep fragments), holding viewing orientation, molecular graph, atom indices, and all ten sampling seeds fixed. For localization jitter, independent zero-centered Gaussian noise was added to both planar axes using a shared normalized noise field scaled to standard deviations of 1, 5, and 10 pixels per axis at the median literature calibration (13.383 pixels/Å). Separately, relative calibration errors were simulated by scaling the estimated pixels per Å by $1 + \epsilon$ (dividing metric planar coordinates by $1 + \epsilon$) for $\epsilon = \pm 0.05, \pm 0.10, \pm 0.20$.

Every one of the 30,000 requests in Table S13 returned a structure, yet at 10 pixels per axis the number of peptides reconstructed within 2 Å of the reference fell sharply from 488 to 72. Notably, these perturbations operate on correctly assigned atoms and do not model atom-correspondence errors.

**Table S13:** Mean selected RMSD for the unperturbed input and paired changes after perturbation (Å).

| Input | GEOM-QM9 | GEOM-Drugs | PDB-Pep |
| --- | ---: | ---: | ---: |
| Clean RMSD | 0.129 | 0.863 | 3.051 |
| 1 px | 0.023 [0.011, 0.035] | −0.026 [−0.090, 0.040] | 0.087 [0.027, 0.148] |
| 5 px | 0.193 [0.179, 0.206] | 0.248 [0.185, 0.311] | 0.908 [0.810, 1.010] |
| 10 px | 0.350 [0.334, 0.365] | 0.471 [0.412, 0.530] | 2.039 [1.911, 2.164] |
| Scale −20% | 0.179 [0.168, 0.191] | 0.375 [0.317, 0.434] | 0.872 [0.770, 0.972] |
| Scale −10% | 0.070 [0.059, 0.081] | 0.120 [0.055, 0.184] | 0.194 [0.117, 0.269] |
| Scale −5% | 0.028 [0.016, 0.040] | 0.033 [−0.032, 0.096] | 0.033 [−0.024, 0.090] |
| Scale +5% | 0.024 [0.015, 0.033] | −0.057 [−0.123, 0.007] | 0.192 [0.139, 0.245] |
| Scale +10% | 0.060 [0.048, 0.071] | 0.028 [−0.038, 0.093] | 0.485 [0.415, 0.554] |
| Scale +20% | 0.136 [0.123, 0.150] | 0.286 [0.221, 0.350] | 1.179 [1.089, 1.269] |

Each change is the perturbed value minus the unperturbed value, with a paired 95% CI. Positive values indicate loss of accuracy. Pixel errors are per-axis standard deviations. Scale errors refer to the estimated pixels per Å. All conditions use Mixed G+S+R with ten attempts.

Figure S4 further compares exact projections with 0%, 20%, and 40% of atoms randomly masked across the same 989 GEOM-QM9, 989 GEOM-Drugs, and 1,000 PDB-Pep targets. Because the random-masking and localization-perturbation series used independent sampling draws, their unperturbed baselines differ marginally (e.g., 3.054 versus 3.051 Å on PDB-Pep).

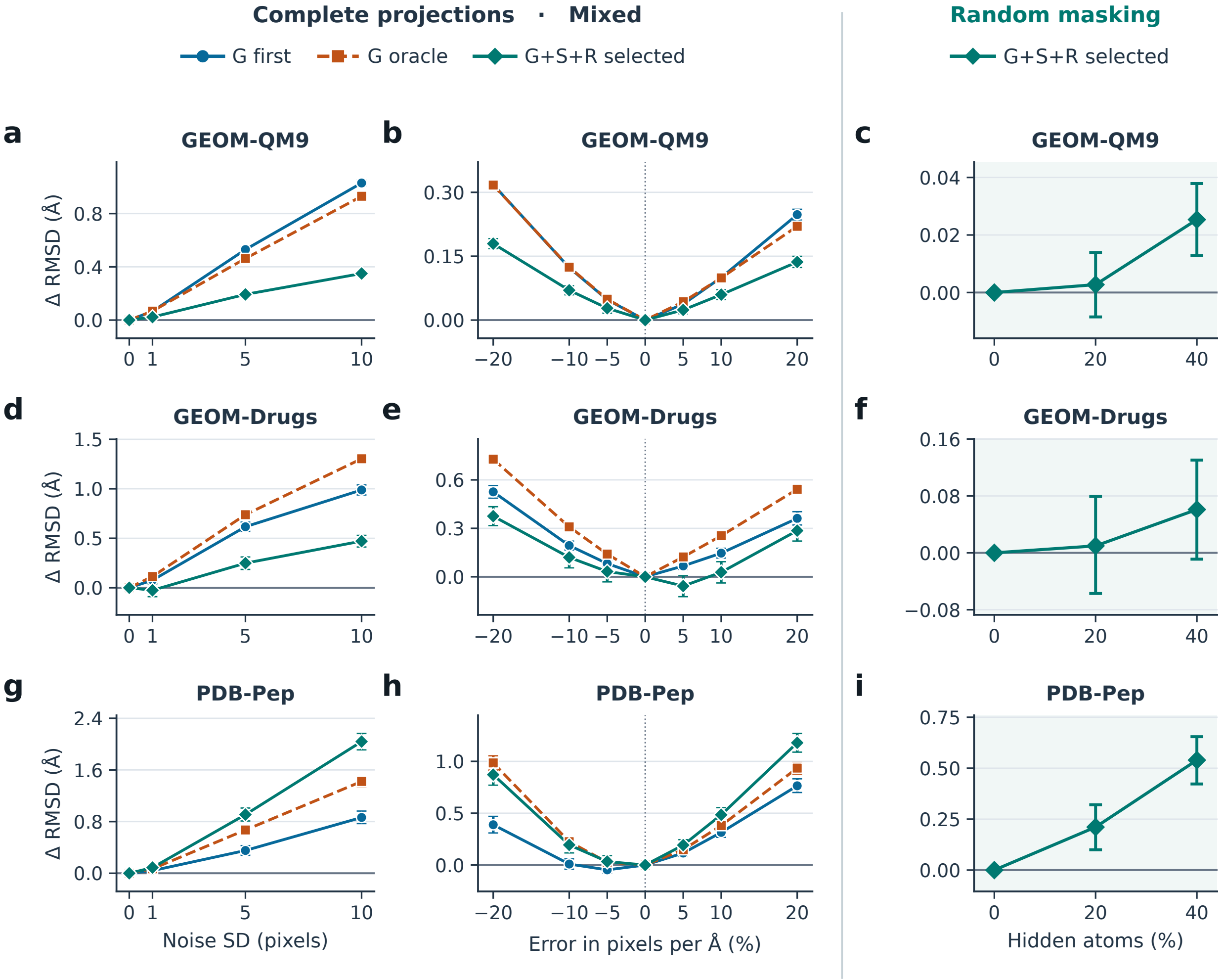


**Figure S4:** Effects of errors in planar observations. Rows show GEOM-QM9, GEOM-Drugs, and PDB-Pep. **(a,d,g)** Gaussian localization noise per axis. **(b,e,h)** Relative error in estimated image scale. First and oracle use raw samples from Mixed. Selected uses Mixed G+S+R. **(c,f,i)** Random masking with exact visible positions and Mixed G+S+R. Points show changes in mean RMSD relative to the unperturbed input in each experiment (Section S10). Bars show paired 95% CIs by molecule or source chain.

### S11 Reconstruction from Published Structural Illustrations

#### S11.1 From Pixels to Observations

During annotation, the user imports a SMILES string alongside an illustration, selects each visible graph atom by index, and marks its pixel coordinates, storing atom index, element, visibility flag, and pixel location while retaining occluded or ambiguous atoms as graph nodes with mask zero. Retrospective records preserve the SMILES string and experimental-structure mapping required for scoring, although they do not log the original provenance of every SMILES string or auxiliary material consulted during annotation.

Image scale $s$ was calibrated as the median ratio of image bond length (in pixels) to graph-derived reference bond length (in Å) across all bonds with two marked endpoints. Marked pixel positions $(u_i, v_i)$ were then converted to metric planar coordinates $((u_i - \bar{u})/s, (\bar{v} - v_i)/s)$ centered over marked atoms, inverting the vertical axis to account for downward image coordinates; because perspective or out-of-plane tilt foreshortens projected bonds, $s$ remains approximate. Across the 19 retained illustrations, peptides spanned 36–146 heavy atoms with 63.0–98.8% observed and calibrated scales of 8.177–37.996 pixels/Å.

In 8UHN, for instance, 35 marked atoms defined 35 visible bonds and yielded $s = 8.278$ pixels/Å: under zero-based graph indexing, carbon atom 0 at $(257.26, 223.92)$ pixels mapped to $(-3.641, -6.148)$ Å (mask 1), whereas unobserved oxygen atom 19 carried mask 0. Whereas the crystallographic mapping is used exclusively for retrospective verification and scoring, the model receives only the molecular graph, observation mask, and calibrated planar coordinates.

#### S11.2 Outcomes for the Original Annotations

All six checkpoints were evaluated across three processing workflows on the original annotations (Table S14), with 12 of the 18 configurations returning structures for all 19 illustrations; per-case outcomes for PDB-Pep Mixed G+S+R appear in Table S15, and Figure S5 plots error against peptide size and atom visibility. Relative to G alone, PDB-Pep Mixed G+S+R lowered mean RMSD by 0.612 Å (case-level 95% CI 0.226–1.039), corresponding to a Holm-adjusted $p$ value of 0.0454 under case-level label exchanges and 0.0586 under publication-level exchanges.

**Table S14:** Selected and offline oracle RMSDs on returned illustrations (Å), 19 requests per row.

| | | | Selected | | | Offline oracle | |
|---|---|---|---|---|---|---|---|
| Weights | Route | $n$ | Mean | 95% CI | Median | Mean | Median |
| QM9 Full | G | 19 | 3.680 | [3.251, 4.108] | 3.714 | 3.492 | 3.395 |
| | G+R | 0 | — | — | — | — | — |
| | G+S+R | 19 | 3.335 | [2.910, 3.740] | 3.432 | 3.110 | 3.135 |
| QM9 Mixed | G | 19 | 4.779 | [4.348, 5.191] | 4.768 | 4.717 | 4.761 |
| | G+R | 0 | — | — | — | — | — |
| | G+S+R | 19 | 4.266 | [3.843, 4.690] | 4.144 | 4.062 | 4.144 |
| Drugs Full | G | 19 | 4.442 | [4.047, 4.824] | 4.389 | 3.710 | 3.485 |
| | G+R | 2 | 2.909 | [2.384, 3.433] | 2.909 | 2.909 | 2.909 |
| | G+S+R | 19 | 3.359 | [2.959, 3.752] | 3.184 | 2.878 | 2.925 |
| Drugs Mixed | G | 19 | 3.177 | [2.763, 3.605] | 2.989 | 2.382 | 2.194 |
| | G+R | 0 | — | — | — | — | — |
| | G+S+R | 19 | 2.828 | [2.359, 3.335] | 2.426 | 2.330 | 2.337 |
| PDB-Pep Full | G | 19 | 4.182 | [3.687, 4.686] | 4.103 | 3.318 | 3.230 |
| | G+R | 0 | — | — | — | — | — |
| | G+S+R | 19 | 3.527 | [2.985, 4.079] | 3.596 | 2.728 | 2.586 |
| PDB-Pep Mixed | G | 19 | 3.150 | [2.615, 3.713] | 2.893 | 2.145 | 2.019 |
| | G+R | 5 | 2.097 | [1.613, 2.581] | 2.046 | 2.097 | 2.046 |
| | G+S+R | 19 | 2.538 | [2.038, 3.092] | 2.063 | 2.002 | 1.896 |

G uses candidate 1. The oracle uses all scorable samples for G, eligible refined candidates for G+R, and candidates eligible after both S and R for G+S+R. Dashes denote no returned structures. Intervals resample cases. For $n = 2$, the endpoints reflect the two individual observations and uncertainty cannot be characterized reliably.

**Table S15:** Illustration-level results for PDB-Pep Mixed.

| Case | Shown/all | % | G | G+R | G+S+R | Oracle | Planar | Index | Visible | Hidden |
| --- | --- | --- | --- | --- | --- | --- | --- | --- | --- | --- |
| 8K4T | 53/61 | 86.9 | 2.144 | 1.415 | 1.286 | 1.286 | 0.421 | 2 | 1.239 | 1.562 |
| 8K4V | 62/66 | 93.9 | 2.053 | — | 2.048 | 1.896 | 0.137 | 7 | 1.939 | 3.306 |
| 8K50 | 60/62 | 96.8 | 2.700 | 2.046 | 1.826 | 1.715 | 0.387 | 5 | 1.756 | 3.304 |
| 8RS8 | 80/81 | 98.8 | 3.107 | — | 3.648 | 3.078 | 0.491 | 6 | 3.650 | 3.559 |
| 8UHN | 35/36 | 97.2 | 2.893 | 2.893 | 2.168 | 1.188 | 0.657 | 5 | 2.063 | 4.507 |
| 8ZVY | 82/107 | 76.6 | 5.042 | — | 5.016 | 2.889 | 0.176 | 8 | 4.273 | 6.914 |
| 9BT3 | 101/127 | 79.5 | 3.712 | 1.594 | 1.546 | 1.546 | 0.214 | 7 | 1.508 | 1.686 |
| 9CDW | 33/47 | 70.2 | 3.710 | — | 3.422 | 3.320 | 0.244 | 4 | 2.765 | 4.613 |
| 9CY4 | 75/85 | 88.2 | 2.407 | — | 2.063 | 1.962 | 0.164 | 2 | 1.951 | 2.763 |
| 9DEK | 110/130 | 84.6 | 4.220 | — | 2.202 | 2.202 | 0.213 | 4 | 2.225 | 2.073 |
| 9DEM | 114/126 | 90.5 | 1.875 | — | 1.313 | 1.313 | 0.163 | 8 | 1.330 | 1.148 |
| 9DI4 | 99/117 | 84.6 | 1.739 | — | 1.642 | 1.551 | 0.207 | 1 | 1.282 | 2.913 |
| 9EB5 | 44/46 | 95.7 | 1.382 | — | 1.304 | 1.304 | 0.151 | 1 | 1.311 | 1.136 |
| 9EB6 | 46/52 | 88.5 | 1.861 | 2.537 | 1.941 | 1.542 | 0.956 | 8 | 2.020 | 1.178 |
| 9F6H | 85/97 | 87.6 | 2.374 | — | 2.275 | 2.201 | 0.340 | 3 | 2.214 | 2.667 |
| 9GFC | 97/112 | 86.6 | 4.042 | — | 4.370 | 2.428 | 0.151 | 7 | 4.551 | 2.945 |
| 9GFE | 72/86 | 83.7 | 4.237 | — | 1.758 | 1.758 | 0.186 | 5 | 1.893 | 0.739 |
| 9GLW | 110/146 | 75.3 | 4.504 | — | 4.786 | 2.256 | 0.160 | 9 | 4.240 | 6.164 |
| 9GLX | 80/127 | 63.0 | 5.846 | — | 3.603 | 2.609 | 0.251 | 4 | 3.430 | 3.879 |

Counts refer to observed and total heavy atoms. G, G+R, and G+S+R give target RMSDs. The offline eligible oracle, projection RMSE, selected index (1–10), and RMSDs for visible and hidden atoms refer to G+S+R. We used the same whole-molecule alignment and symmetry assignment for both subsets. All errors are in Å. Dashes denote nonreturns.

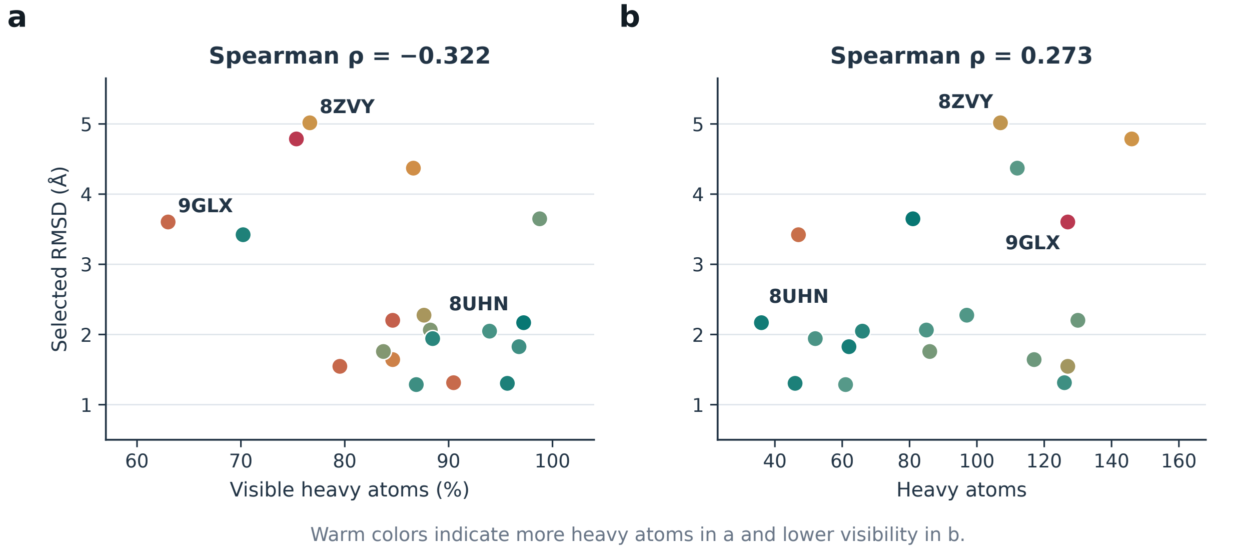



**Figure S5:** Size, visibility, and reconstruction of the 19 illustrations. **(a)** Fraction of visible atoms. **(b)** Total heavy-atom count. Each point represents one peptide using its original annotation and the PDB-Pep Mixed G+S+R output. Rank correlations are descriptive. Regional errors after whole-molecule alignment appear in Table S15.

#### S11.3 Variation within and between Annotators

Two annotators independently labeled all 19 illustrations on three occasions each, with the initial round by annotator A (A1) serving as the input for main Figure 5 and all original clicks retained (including isolated large displacements in 9EB6 A1 and 9GFC B1). Planar disagreement was computed as the two-dimensional Euclidean RMSD over atoms marked in both annotations within the original image frame, scaled via each case's A1 calibration factor (distinct from the component-wise projection RMSE of a prediction), while visibility agreement was quantified as the intersection-over-union of marked atom sets; during generation, each annotation used its own mask, centroid, and calibrated scale.

For each image, three intra-annotator repeat pairs per annotator and nine inter-annotator pairs were averaged within the image before weighting all 19 images equally (Table S16). Because the five subsequent annotations of 9DI4 used a different atom ordering and zwitterionic representation—with topological symmetry over 18 of its 117 heavy atoms admitting 32 equivalent mappings—a single fixed mapping was applied; excluding 9DI4 shifted mean inter-annotator planar RMSD slightly from 0.787 to 0.791 Å and mean absolute reconstruction-error difference from 0.628 to 0.645 Å.

All six inputs per illustration were inferred on identical hardware under matched seeds, returning valid structures for all 114 requests. Regenerating the A1 inputs reproduced the exact selected candidate indices of main Figure 5 across all 19 cases, with both mean RMSDs rounding to 2.538 Å, and pairwise comparisons involving A1 used the regenerated predictions.

**Table S16:** Variation in annotations and reconstructions across the 19 illustrations (Å).

| Measure | A–A | B–B | Within | A–B | A–B minus within [95% CI] |
| --- | --- | --- | --- | --- | --- |
| Planar RMSD | 0.637 | 0.781 | 0.709 | 0.787 | 0.078 [0.042, 0.121] |
| Prediction RMSD | 1.659 | 1.814 | 1.737 | 1.829 | 0.093 [0.014, 0.173] |
| Absolute error difference | 0.686 | 0.547 | 0.616 | 0.628 | 0.012 [−0.065, 0.105] |

Within averages the two same-annotator comparisons before rounding. A–B compares different annotators. Prediction RMSD aligns two predicted structures to each other. Absolute error difference compares their RMSDs from the same experimental structure. Intervals use paired resampling of images. The mean absolute error difference for A–B had a 95% CI of 0.427–0.857 Å.

Across annotators, mean click RMSD was 13.54 pixels, mean visible-atom overlap was 0.905, and calibrated scales differed by an average of 4.49% relative to the pair mean. Mean reconstruction RMSDs across rounds A1–A3 were 2.538, 2.159, and 2.002 Å, compared with 2.692, 2.602, and 2.526 Å across B1–B3; among the five paired contrasts against A1, only A3 had a pointwise 95% CI excluding zero (−0.536 Å, CI −1.028 to −0.105), and with only two annotators the underlying source of this variation remains uncertain.

#### S11.4 Classical Starts for the Same Illustrations

Each initializer attempted ten starting conformers per illustration: whereas MolLift succeeded on all ten attempts for every case, ETKDGv3 produced nine starts for 8K4V, six for 8RS8, one for 8ZVY, and ten for the remaining 16 cases. In the projection-only diagnostic, each start was aligned by proper rotation and in-plane translation at fixed scale before selecting the conformer with minimum component RMSE over visible atoms, yielding mean selected RMSDs of 4.709 Å for ETKDGv3 versus 3.404 Å for MolLift (paired difference 1.305 Å, 95% CI 0.669–1.925; closest raw starts averaged 4.432 and 2.145 Å, respectively). For main Figure 5c, Holm adjustment was applied across six comparisons together—selected and oracle endpoints under projection-only ranking, S, and S+R—adjusting case-level and publication-level analyses separately.

Passing the same starting conformers through S+R (orienting ETKDGv3 starts as in Section S6.3) reduced the mean paired RMSD difference (ETKDGv3 minus MolLift) to 0.252 Å after Solver selection (95% CI −0.365 to 0.872; main Figure 5c). After single-candidate refinement, mean selected RMSDs stood at 2.791 Å for ETKDGv3 versus 2.538 Å for MolLift (offline eligible oracles: 2.305 versus 2.002 Å), leaving a final paired difference of 0.253 Å (95% CI −0.365 to 0.874 by case; −0.334 to 0.877 by publication), with MolLift lower in 12 cases and ETKDGv3 in seven (or 0.346 Å across the 16 cases with ten starts from both initializers). Thus, the choice of starting generator exerted a substantially stronger influence under projection-only ranking than after shared geometric optimization and refinement.

### S12 Computational Cost

#### S12.1 Generation on Matched Molecules

For each method and dataset, 1,000 test positions were scheduled by dispatching each distinct molecule once to a resident process initialized per dataset and requesting ten finite conformers; recorded durations spanned feature preparation, any first-shape compilation, sampling, and coordinate output while excluding initial model loading. All jobs received eight physical CPU cores, with GPU methods executing on dedicated NVIDIA GeForce RTX 5090 cards (one per dataset) and ETKDGv3 running exclusively on CPU. Table S17 summarizes matched requests on which all six generators returned ten finite candidates, independent of downstream steric or stereochemical validation.

Resident host memory for the process tree and driver-reported GPU memory for the process were polled at roughly 0.1 s intervals as well as immediately before and after each request; reported peaks include resident model memory, though brief transient spikes may escape polling during very fast requests.

**Table S17:** Time to generate ten candidates and sampled peak memory on matched requests.

| | | | Seconds | | | Host MiB | | GPU MiB | |
|---|---|---|---|---|---|---|---|---|---|
| GEOM | Generator | Ten | Median | IQR | P90 | Med. | Max. | Med. | Max. |
| QM9 | MolLift G | 989 | 0.496 | [0.488, 0.506] | 0.519 | 1340 | 1348 | 736 | 756 |
| | ETKDGv3 | 945 | 0.014 | [0.012, 0.017] | 0.023 | 73 | 75 | — | — |
| | ET-Flow | 998 | 0.888 | [0.871, 0.904] | 0.922 | 1940 | 1941 | 876 | 966 |
| | DiTMC | 998 | 0.875 | [0.840, 0.919] | 1.018 | 4820 | 5460 | 1726 | 1732 |
| | Torsional Diffusion | 942 | 0.370 | [0.353, 0.391] | 0.412 | 2120 | 2120 | 1656 | 1950 |
| | MCF | 996 | 17.166 | [17.084, 17.247] | 17.337 | 3091 | 3091 | 1266 | 1266 |
| Drugs | MolLift G | 990 | 0.813 | [0.745, 0.886] | 0.960 | 1364 | 1364 | 2604 | 2604 |
| | ETKDGv3 | 999 | 0.081 | [0.059, 0.106] | 0.137 | 86 | 86 | — | — |
| | ET-Flow | 1000 | 1.863 | [1.591, 2.063] | 2.192 | 1967 | 1967 | 2476 | 2476 |
| | DiTMC | 1000 | 0.696 | [0.575, 10.370] | 21.250 | 9754 | 11033 | 2306 | 2326 |
| | Torsional Diffusion | 999 | 0.719 | [0.668, 0.786] | 0.847 | 2130 | 2131 | 5592 | 7042 |
| | MCF | 1000 | 20.853 | [19.254, 23.183] | 25.811 | 3069 | 3092 | 1266 | 1266 |

Ten counts molecules with ten finite candidates among 1,000 planned requests for the individual generator. Time and memory use the 936 common molecules in QM9 or 989 in Drugs. IQR shows quartile endpoints and P90 the 90th percentile. The memory columns report the median and maximum of per-request sampled peaks. A dash indicates CPU-only execution.

#### S12.2 Processing Time by Molecular Size and Candidate Budget

Table S18 breaks down single-molecule processing times on the hardware specified above; with model weights resident in memory and ten candidates per request, Solver optimization accounted for a median of 81.1% of total runtime on GEOM-Drugs.

In the candidate-budget comparison, each molecule and budget $K$ executed in an isolated process, with timing spanning from completion of input and model loading through coordinate output.

**Table S18:** Median processing times for G+S+R by molecular size and candidate budget (s).

*A. Resident model, ten candidates per request*

| GEOM | Heavy atoms | Run | Output | G | S | R (est.) | Total (est.) |
|---|---|---|---|---|---|---|---|
| QM9 | 5–6 | 13 | 13 | 0.476 | 1.534 | 0.006 | 2.057 |
| | 7 | 22 | 22 | 0.477 | 1.605 | 0.008 | 2.134 |
| | 8 | 136 | 136 | 0.478 | 1.802 | 0.009 | 2.319 |
| | 9 | 818 | 818 | 0.484 | 1.830 | 0.011 | 2.367 |
| | All | 989 | 989 | 0.483 | 1.810 | 0.011 | 2.352 |
| Drugs | 7–21 | 263 | 263 | 0.830 | 3.533 | 0.027 | 4.465 |
| | 22–25 | 284 | 284 | 0.844 | 3.954 | 0.038 | 4.920 |
| | 26–28 | 209 | 209 | 0.862 | 4.378 | 0.045 | 5.362 |
| | 29–65 | 234 | 234 | 0.894 | 4.913 | 0.059 | 5.964 |
| | All | 990 | 990 | 0.853 | 4.144 | 0.040 | 5.121 |

*B. One process per request, all sizes*

| GEOM | Heavy atoms | $K$ | Run | G | S | R (est.) | Total (est.) |
|---|---|---|---|---|---|---|---|
| QM9 | All | 1 | 989 | 0.774 | 1.434 | 0.046 | 2.371 |
| | | 5 | 989 | 0.773 | 2.014 | 0.011 | 2.925 |
| | | 10 | 989 | 0.788 | 2.184 | 0.010 | 3.118 |
| Drugs | All | 1 | 990 | 0.779 | 1.986 | 0.071 | 2.946 |
| | | 5 | 990 | 0.810 | 2.434 | 0.032 | 3.410 |
| | | 10 | 990 | 0.843 | 2.951 | 0.031 | 3.966 |

Run counts executed requests, including nonreturns. Output counts returned structures. Medians are computed per column and need not add to the median total.
